# Identification of TAX1BP3 as an essential regulator of junctional complexes required for right ventricular development and arrhythmogenic cardiomyopathy

**DOI:** 10.64898/2026.11.30.768367

**Authors:** Wenjing Guo, Jiamin Ye, Manting Liao, Yu Xia, Wenjie Guo, Boliang Chen, Xianbao Wang, Zexuan Lin, Xin Feng, Hui Shen, Yifei Li, Shuanglun Xie, Le Li, Fengxian Li, Hongfei Zhang, Tongbin Wu, Kunfu Ouyang, Fujian Lu, Hanyan Yang, Canzhao Liu

**Affiliations:** Department of Cardiology, Laboratory of Heart Center, Translational Medicine Research Center, Zhujiang Hospital, Southern Medical University, Guangzhou, Guangdong, 510280, China; Guangdong Provincial Key Laboratory of Cardiac Function and Microcirculation, Guangdong Provincial Biomedical Engineering Technology Research Center for Cardiovascular Disease, Guangzhou, Guangdong, 510280, China; Neurosurgery Center, Department of Cerebrovascular Surgery, The Engineering Technology Research Center of Education Ministry of China on Diagnosis and Treatment of Cerebrovascular Disease, Zhujiang Hospital, Southern Medical University, Guangzhou, Guangdong, 510280, China; Institutes of Biomedical Sciences, Department of Cardiology, Zhongshan Hospital, Fudan University, Shanghai Institute of Cardiovascular Diseases, Shanghai, China; Department of Cardiology, Affiliated Hospital of Yangzhou University, Yangzhou University, Yangzhou 225001, China; Key Laboratory of Birth Defects and Related Diseases of Women and Children of MOE, Department of Pediatrics, West China Second University Hospital Sichuan University, Chengdu, Sichuan 610041, China; Department of Cardiology, Sun Yat-Sen Memorial Hospital, Sun Yat-Sen University, Guangzhou, Guangdong, 510120, China; Department of Anesthesiology, Zhujiang Hospital, Southern Medical University, Guangdong, Guangdong, 510282, China; Department of Biomedical Research and Translational Medicine, Masonic Medical Research Institute, 2150 Bleecker Street, Utica, NY 13501, USA; Department of Cardiovascular Surgery, Peking University Shenzhen Hospital, Shenzhen, Guangdong, 518036, China

**Keywords:** sudden cardiac death, intercalated disc, adherens junction, junctional complexes, desmosome

## Abstract

Arrhythmogenic right ventricular cardiomyopathy (ARVC) is a major cause of sudden cardiac death (SCD) in young adults and athletes. Although pathogenic variants in desmosomal genes account for the majority of genetically defined cases, a substantial proportion of patients lack identifiable mutations, posing significant challenges for molecular diagnosis, risk stratification, and development of mechanism-based therapies. Here, we identified the PDZ-domain protein TAX1BP3 as a candidate ARVC-associated gene and investigated its pathogenic role using complementary in vivo genetic models, single-cell transcriptomics, proximity-labeling proteomics, and biochemical approaches. Cardiomyocyte-specific deletion of Tax1bp3 caused early-onset right ventricular (RV) dilation, ventricular arrhythmias, fibrofatty myocardial replacement, and progressive cardiac dysfunction, recapitulating key clinical features of human ARVC. Single-cell transcriptomic profiling and proteomic mapping revealed that TAX1BP3 regulates RV homeostasis through the adherens junction network rather than canonical desmosomal complexes. Mechanistically, TAX1BP3 interacted with and stabilized the IASPP through a BRCC3-dependent pathway, promoting cardiomyocyte survival and proliferation during RV development. Furthermore, a knock-in mouse carrying the patient-derived TAX1BP3 I33T variant developed an ARVC-like phenotype comparable to Tax1bp3 deficiency, providing in vivo evidence of its pathogenicity. These findings expand the genetic and mechanistic landscape of ARVC beyond desmosomal compartment and identify a previously unrecognized mechanism underlying arrhythmogenic cardiomyopathy. By linking a human-associated TAX1BP3 variant to disease pathogenesis, this study provides a potential molecular basis for improving genetic diagnosis, enabling early identification of individuals at risk for SCD, and guiding future precision therapeutic strategies for patients with currently unexplained arrhythmogenic cardiomyopathy.

## Introduction

Arrhythmogenic Right Ventricular Cardiomyopathy (ARVC) is an inheritable cardiomyopathy characterized by life-threatening arrhythmias and an increased risk of sudden cardiac death(1–4). Pathologically, ARVC is defined by the progressive fibrofatty infiltration of the ventricular myocardium, where healthy cardiomyocytes are supplanted by adipocytes and fibrous tissue. Intercalated discs are specialized junctional complexes between adjacent cardiomyocytes that are essential for mechanical coupling and electrical signal propagation. The intercalated disc is composed of multiple junctional structures, including fascia adherens, desmosomes, and gap junctions, which collectively ensure structural integrity and rapid electrical conduction across the myocardium. Disruption or remodeling of intercalated discs can disrupt cardiomyocyte adhesion and electrical conduction, thereby promoting arrhythmogenesis and pathological cardiac remodeling(4, 5). To date, mutations causing ARVC have been identified predominantly in genes encoding the five major components of the desmosomes, including desmoplakin (DSP), junction plakoglobin (JUP), plakophilin-2 (PKP2), desmoglein-2 (DSG2), and desmocollin-2 (DSC2)(6–11), highlighting the critical role of desmosomal integrity in maintaining intercalated disc function. However, pathogenic variants in desmosomal genes account for only approximately half of ARVC cases, suggesting that additional disease-associated genes and regulatory mechanisms remain to be identified(12, 13). Consequently, the molecular basis and regulatory networks underlying ARVC pathogenesis remain incompletely understood(14, 15).

Recent genomic studies have expanded the genetic landscape of arrhythmogenic cardiomyopathy to include several non-desmosomal genes. Among these candidates, TAX1BP3 has recently emerged as a potential disease-associated gene in cardiomyopathy. A homozygous missense mutation in TAX1BP3 (c.98T>C; p.Ile33Thr) was identified in families presenting with dilated cardiomyopathy and with a prominent right ventricle (RV) failure(16). In addition, recent evidence identified a TAX1BP3 (p.M78T/del) variant associated with a severe form of autosomal recessive pediatric-onset arrhythmogenic cardiomyopathy, suggesting that TAX1BP3 may represent a novel pathogenic gene contributing to ARVC. Previous studies using patient-derived induced pluripotent stem cell-derived cardiomyocytes (iPSC-CMs) and tamoxifen-inducible cardiomyocyte-specific TAX1BP3 knockout mice (AlphaMHC-MerCreMer) have suggested that TAX1BP3 deficiency may promote arrhythmogenesis through sarcoplasmic reticulum (SR)-mediated Ca² leak. Unexpectedly, inducible TAX1BP3 deletion did not result in detectable changes in cardiac histology or ECG(17). Nevertheless, the direct molecular targets of TAX1BP3 and the precise mechanisms by which it regulates cardiac structure and function—particularly in RV dysfunction—remain largely unknown. These knowledge gaps highlight that the molecular basis underlying TAX1BP3 associated ARVC pathogenesis is still incompletely understood.

Here, we generated conditional Tax1bp3 knockout mice by crossing Tax1bp3 Floxed mice with Xmlc2-Cre or cTnT-Cre and found that Tax1bp3 knock out resulted in marked RV dilation accompanied by fibrofatty deposition in the ventricular free wall and severe arrhythmias, recapitulating key features of ARVC. Notably, these phenotypes were observed as early as postnatal day 1, which differs from previous findings using tamoxifen-inducible knockout models(17). Single-cell RNA sequencing of E13.5 hearts combined with immunofluorescence analyses revealed that Tax1bp3 deficiency specifically reduces cardiomyocyte proliferation in the RV. BioID2 proximity labeling coupled with proteomic analysis identified TAX1BP3 as an important regulator of adherens junctions, rather than a component of desmosomes, which have traditionally been considered central to ARVC pathogenesis. We further demonstrated that TAX1BP3 enhances IASPP protein stability in a BRCC3-dependent manner, thereby regulating cardiomyocyte proliferation and apoptosis and contributing to the pathological progression of ARVC. Importantly, generation of a Tax1bp3 I33T knock-in mouse model demonstrated that the human mutation TAX1BP3 (c.98T>C; p.Ile33Thr) faithfully recapitulates the ARVC phenotype in vivo. This study identifies TAX1BP3 as a previously unrecognized regulatory component of the intercalated disc and reveals a novel molecular mechanism underlying ARVC, providing insight into disease pathogenesis in patients carrying TAX1BP3 mutations.

## Methods

All essential data, analytical methodologies, experimental materials, and relevant references are provided within the main article and the accompanying Supplemental Material. Antibody, reagents and primers used in this study are summarized in Supplemental Table S1-S4.

### Data Availability

The sequencing datasets generated and analyzed during the current study have been deposited in the National Center for Biotechnology Information database. Single-cell RNA sequencing data from embryonic day 13.5 control and Tax1bp3-deficient mouse hearts are available under BioProject accession number PRJNA1455351. Single-cell RNA sequencing data from embryonic day 18.5 control and Tax1bp3-deficient mouse hearts are available under BioProject accession number PRJNA1457753. Bulk RNA sequencing data from fluorescence-activated cell sorting–purified embryonic day 16.5 cardiomyocytes isolated from control and cardiomyocyte-specific Tax1bp3 knockout mice are available under BioProject accession number PRJNA1457923. Processed data are available from the corresponding author upon reasonable request. All other supporting data are included within the article and its Supplemental Material.

### Statistical Analysis

All data were obtained in three or more independent experiments and are shown as the mean ± SEM, with a P value ≤ 0.05 considered statistically significant. Data normality was assessed using a Shapiro-Wilk test. Differences between the two groups were compared using Mann-Whitney test and unpaired t-tests and differences among more than two groups were compared using one-way analysis of variance (ANOVA) followed by Tukey’s multiple comparisons post-hoc test with 95% CI. Each independently conducted experiment is considered a biological replicate. Numbers of replicates in the figure legends indicate biological replicates. All graphs were generated and statistical analyses were conducted with Graph Pad Prism 8.0 software.

## Results

### Cardiomyocyte-specific Tax1bp3 ablation results in early-onset RV structural abnormalities and fibrofatty infiltration

To precisely investigate the cardiac-specific role of TAX1BP3 in the heart, we generated a cardiomyocyte-specific Tax1bp3 knockout mouse model (cKO) by crossing Tax1bp3-floxed mice with a transgenic line expressing Cre recombinase under the control of the cardiomyocyte-specific Xmlc2 promoter(18, 19) (Figure 1A). This Cre line has been previously validated to mediate efficient recombination in cardiomyocytes without causing detectable cardiac abnormalities(19, 20). Genotyping verified the specific allele combinations for the conditional knockout, floxed, and wild-type mice (Figure 1B). TAX1BP3 was markedly reduced in the hearts of cKO mice compared to CTRL littermates (Figure 1C, D).

**Figure 1.**
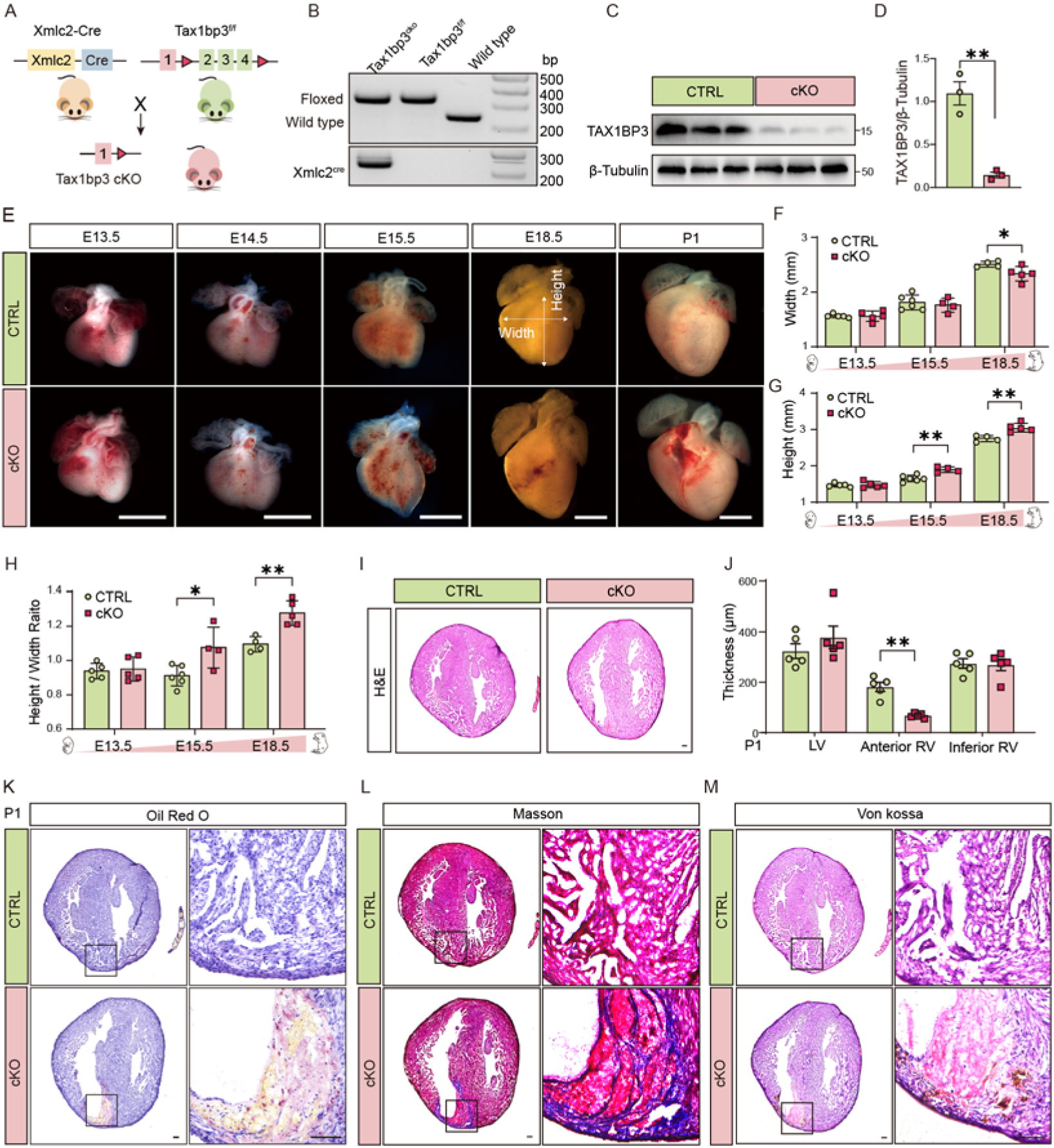
Tax1bp3 cKO results in early onset RV structural abnormalities and fibrofatty infiltration. **(A)** Schematic of the strategy used to generate Tax1bp3 cKO mice by crossing Tax1bp3 floxed mice with Xmlc2-Cre mice. **(B)** Genotyping of Tax1bp3 cKO mice by PCR amplification of genomic DNA using primers specific for the floxed and Cre alleles. **(C and D)** Representative immunoblot analysis (C) and quantification (D) showing efficient deletion of TAX1BP3 in hearts from CTRL and Tax1bp3 cKO mice (n=3 mice per group). **(E-H)** Representative whole-heart images (E) and quantification of cardiac width (F), height (G), and height-to-width ratio (H) at embryonic day E13.5, E14.5, E15.5, E18.5, and postnatal day 1 (P1) from CTRL and cKO mice (n=4-6 mice per time point). Scale bar, 1 mm. **(I-J)** Representative hematoxylin and eosin-stained heart sections (I) and quantification of wall thickness in the LV, anterior RV, and inferior RV (J) from P1 CTRL and cKO mice (n=5 mice per group). Scale bar, 100 μm. **(K–M)** Representative images of P1 heart sections stained with Oil Red O (K), Masson’s trichrome (L), and Von Kossa (M) from CTRL and cKO mice. Scale bar, 100 μm. Data are mean ± SEM. *P<0.05, **P<0.01 for the indicated comparisons.

To determine the role of TAX1BP3 in cardiac function, we examined macroscopic cardiac morphology across embryonic and early postnatal stages. Morphometric analysis revealed a progressive and significant increase in cardiac height and an elevated height-to-width ratio in cKO hearts compared to control littermates. These findings suggest abnormal elongation of the ventricular axis during late embryonic development (Figure 1E-H). Notably, at postnatal day 1, white plaque-like infiltrates were observed on the anterior wall of the heart near the outflow tract adjacent to the interventricular septum (IVS) in knockout mice (Figure 1E). This remarkably unexpected phenotype was further confirmed using cTnT-Cre (Figure S1A). Despite significant structural abnormalities in the hearts of cKO mice, left ventricular (LV) function remained largely unchanged at this stage (Figure S2 A, B). We next performed histological analyses at P1 stage to assess the alterations in ventricular architecture. Compared with control hearts, cKO hearts at P1 exhibited a markedly thinning ventricular wall at the anterior region adjacent to the RV and IVS without affecting the thickness of the LV, or inferior RV wall (Figures 1I, J). To further characterize the composition of infiltrative plaques, histological analyses were performed. Congo red staining was negative, excluding amyloid deposition (Figure S2 C). Masson’s trichrome, Oil Red O, and Von Kossa staining were positive, revealing lipid accumulation, fibrotic deposition, and mineralization within the affected regions (Figure 1 K-M). Collectively, these data demonstrate that embryonic loss of TAX1BP3 in cardiomyocytes leads to progressive RV-specific structural remodeling characterized by fibrofatty replacement and mineralization.

### Loss of Tax1bp3 in cardiomyocytes recapitulates an ARVC-like phenotype in adult mice

Given the fibrofatty replacement of the ventricular wall is a hallmark pathological feature of ARVC, we next evaluated cardiac structure and function in 8-week-old cKO mice that survived the perinatal period without ventricular wall rupture. Echocardiographic analysis revealed pronounced RV dilation, as indicated by significant increases in both right ventricular internal diameter at end-systole (RVIDs) and end-diastole (RVIDd) compared with control littermates (Figure 2A, B). cKO mice also exhibited impaired LV systolic function, evidenced by reduced left ventricular ejection fraction (LVEF) and fractional shortening (LVFS), together with increased left ventricular internal diameter at end-systole (LVIDs) (Figure 2B), suggesting that primary RV dysfunction imposes a secondary burden on left ventricular performance. Consistently, HW/BW and HW/TL ratios were significantly elevated in cKO mice, indicating marked ventricular remodeling (Figure 2B). In line with the pathological manifestations observed during embryonic development, histological analysis further confirmed that this structural remodeling was accompanied by extensive intramyocardial adipose infiltration (Figure 2C), together with persistent intramyocardial fibrosis (Figure 2D), and severe right ventricular dilation (Figure 2E). These ARVC-like pathological abnormalities progressed with age and became more severe at 12 weeks of age (Figure S3). Electrocardiographic recordings further revealed low QRS voltage and prolongation of QRS duration (Figure 2F–G) under basal conditions. Following isoproterenol challenge, TAX1BP3 cKO mice exhibited a markedly increased incidence of premature ventricular contractions (PVCs) (Figure 2H–I). Notably, these arrhythmic phenotypes became even more pronounced with aging, as 16-week-old cKO mice developed frequent spontaneous PVCs and nonsustained ventricular tachycardia (NSVT) in 2 mice even under basal conditions (Figure S4). Taken together, these findings demonstrate that cardiomyocyte-specific loss of Tax1bp3 is sufficient to recapitulate the characteristic structural and pathological features of ARVC.

**Figure 2.**
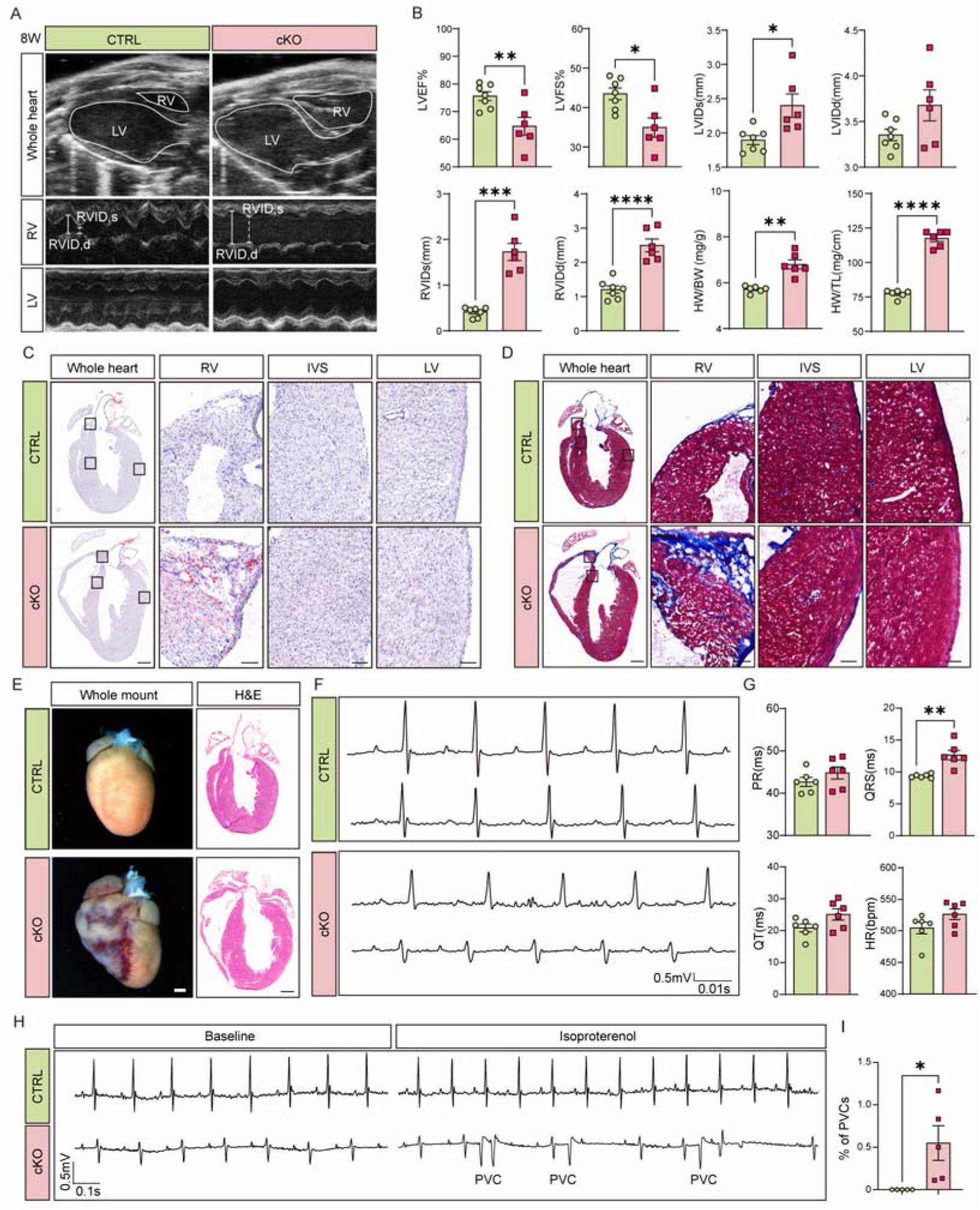
Cardiomyocyte-specific deletion of Tax1bp3 results in ARVC in adult mice. **(A)** Representative B-mode (top) and M-mode (bottom) echocardiographic images of the LV and RV in CTRL and cKO mice at 8 weeks of age. **(B)** Quantification of cardiac function and geometry, including LVEF, LVFS, LV and RV end-systolic and end-diastolic internal diameters (LVIDs, LVIDd, RVIDs, and RVIDd), and the ratios of HW/BW and HW/TL in CTRL and cKO mice (n=6–7 mice per group). **(C and D)** Representative histological sections stained with Oil Red O to assess lipid accumulation (C) and with Masson’s trichrome to assess interstitial fibrosis (D). Images show whole-heart cross-sections together with higher-magnification views of the RV, IVS, and LV. **(E)** Representative whole-mount heart images (left) and hematoxylin and eosin-stained longitudinal sections (right) showing ventricular dilation and wall thinning in cKO mice. **(F-G)** Representative electrocardiographic tracings (F) and quantification of electrocardiographic parameters at the age of 8-week-old mice, including PR interval, QRS duration, QT interval, and heart rate (HR) (G) in CTRL and cKO mice (n=6 mice per group). (H and I) Representative ECG of CTRL and cKO mice at the age of 8-week-old mice after adrenergic stimulation with isoproterenol (2mg/kg body weight i.p.) for 5 min. Scale bars, vertical, 0.5 mV; horizontal, 0.1s (H). Percent PVCs (% PVCs), respectively, obtained from the entire 5-minute ECG recording for each animal after isoproterenol stimulation (I). Data are presented as mean ± SEM. Statistical significance was determined by unpaired 2-tailed Student’s t test. *P<0.05, **P<0.001, ***P<0.001, ****P<0.0001 versus the CTRL group. Scale bars, 100 μm.

### scRNA-seq reveals chamber-specific transcriptional reprogramming in Tax1bp3-deficient hearts

To define the cellular basis underlying these structural abnormalities in Tax1bp3-deficient hearts, we performed single-cell RNA sequencing (scRNA-seq) on E18.5 control and cKO hearts and compared their cellular composition (Figure 3A). After quality control, 22,945 cells were retained for downstream analysis. Unsupervised clustering identified 10 distinct clusters, which were annotated based on canonical marker-gene expression as cardiomyocytes (Ttn, Tnni1), coronary vascular endothelial cells (Pecam1, Fabp4), endocardial endothelial cells (Npr3), epicardial cells (Dlk1, Sulf1), fibroblasts (Col1a1), macrophage/monocyte populations (Cd14, Lyz2), mast cells (Cma1, Tpsb2), pericytes (Pdgfrb, Rgs5), platelets (Pf4, P2ry12), and vascular smooth muscle cells (Myh11) (Figure 3B, Figure S5). Tax1bp3 deficiency resulted in marked remodeling of the cardiac cellular landscape, characterized by a substantial reduction in cardiomyocytes (70% to 36%) and expansion of non-myocyte populations (Figure 3C). In particular, epicardial cells (15% to 25%), fibroblasts (2% to 13%), and macrophage/monocyte populations (1% to 12%) were significantly increased (Figure 3C), indicating disruption of myocardial homeostasis and activation of stromal and immune compartments. Immunofluorescence data confirmed the extensive aggregation of macrophages/monocytes in regions with fibrofatty infiltration and calcification (Figure S6). Further analysis revealed a striking enrichment of an Spp1 macrophage/monocyte subset in cKO hearts (Figure 3D). These cells exhibited elevated expression of Gpnmb and Fabp5, and differentially expressed genes (DEGs) enrichment analysis indicated significant enrichment of pathways associated with lipid localization and transport, consistent with a fibrofatty remodeling–associated transcriptional program. These findings implicate this macrophage/monocyte population in tissue remodeling and lipid-associated processes within the diseased myocardium (Figure 3D, E).

**Figure 3.**
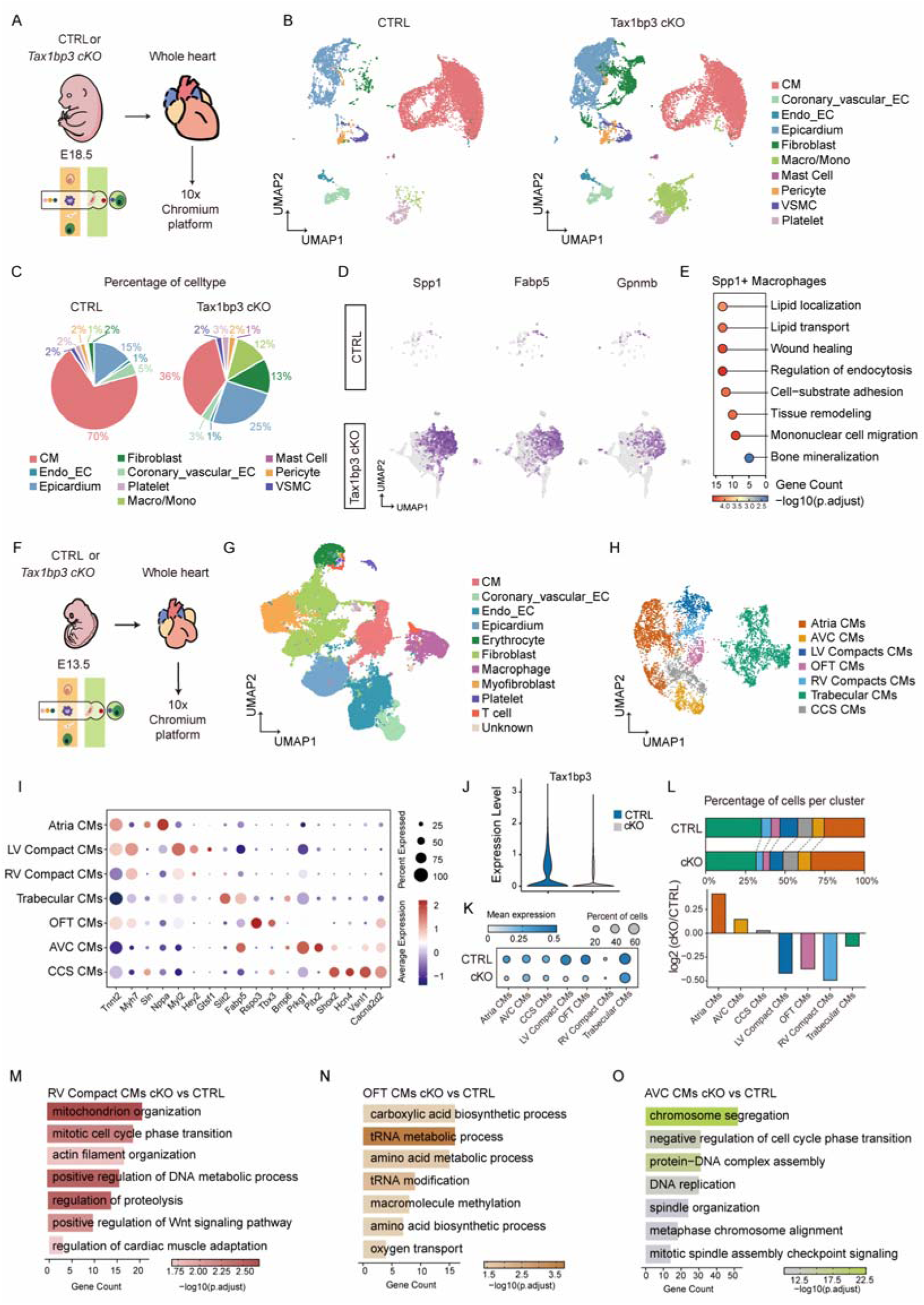
Tax1bp3 deficiency drives chamber-specific transcriptional alterations in the heart. **(A)** Schematic overview of the scRNA-seq workflow for E18.5 CTRL and cKO whole hearts. **(B)** UMAP plots illustrating major cell populations in E18.5 CTRL and cKO hearts. **(C)** Pie charts depicting the relative proportions of identified major cell types. **(D)** Feature plots demonstrating the expression of osteogenic marker genes (Spp1, Fabp5, and Gpnmb) within the macrophage/monocyte clusters. **(E)** GO biological process enrichment analysis of Spp1+ macrophages. **(F)** Schematic of the scRNA-seq workflow for E13.5 CTRL and cKO whole hearts. **(G)** UMAP embedding of all identified global cell populations at E13.5. **(H)** UMAP projection of subclustered CMs annotated by distinct anatomical regions. **(I)** Dot plot of canonical marker genes utilized to define distinct CM subclusters. **(J and K)** Violin plots (J) and dot plot (K) verifying the ablation of Tax1bp3 expression in cKO CM subclusters compared to CTRL. **(L)** Stacked bar charts (top) and corresponding log2 fold-change analysis (bottom) comparing the relative proportions of CM subpopulations between CTRL and cKO hearts. **(M–O)** GO enrichment analysis of DEGs in RV compact CMs (M), outflow tract CMs (N), and atrioventricular canal CMs (O) from cKO versus CTRL hearts. AVC indicates atrioventricular canal; CCS, cardiac conduction system; CM, cardiomyocyte; Endo_EC, endothelial cells; Fibro, fibroblasts; LV, left ventricle; Macro/Mono, macrophages/monocytes; OFT, outflow tract; RV, right ventricle; and VSMC, vascular smooth muscle cells.

To determine whether these abnormalities arise prior to overt pathological remodeling, we performed scRNA-seq on E13.5 control and cKO hearts (Figure 3F). After filtering, a total of 48,323 cells were retained for downstream analysis. Unsupervised clustering identified 11 distinct clusters, and cell identities were assigned based on canonical marker gene expression (Figure 3G, Figure S7). To achieve higher-resolution analysis, we extracted the cardiomyocyte population from the E13.5 dataset. A total of 5,332 cardiomyocytes were retained, re-clustered, and annotated according to previously reported marker gene expression(21–23). These subclusters were identified as atrial cardiomyocytes (Nr2f1/Sln), outflow tract (OFT) cardiomyocytes (Rspo3/Tbx3), atrioventricular canal (AVC) cardiomyocytes (Hcn4), trabecular cardiomyocytes (Slit2), and ventricular cardiomyocytes (Myh7/Myl2). Within the ventricular compartment, cells with high expression of Gtsf1 and Hey2 were annotated as RV compact cardiomyocytes, whereas the remaining ventricular cardiomyocytes were classified as LV compact cardiomyocytes (Figure 3H, I). We next confirmed that Tax1bp3 expression was reduced across all annotated cardiac clusters in cKO hearts (Figure 3J). Notably, the relative proportions of LV and RV compact cardiomyocytes were decreased in cKO hearts, with the reduction being more pronounced in the RV, suggesting that Tax1bp3 deficiency disrupts chamber-specific lineage balance during heart development (Figure 3K, L).

To further define the molecular consequences of Tax1bp3 loss in E13.5 cardiomyocyte subpopulations, we performed DEGs analysis between KO and CTRL cells within each annotated subtype, followed by GO enrichment analysis. This revealed marked regional heterogeneity in the transcriptional response to Tax1bp3 deficiency. In RV compact cardiomyocytes, DEGs were enriched for biological processes related to mitochondrion organization, mitotic cell cycle phase transition, actin filament organization and regulation of Wnt signaling, indicating disrupted cardiomyocyte proliferation and structural maturation programs (Figure 3M). In OFT cardiomyocytes, enriched terms included carboxylic acid biosynthetic process, tRNA metabolism, amino acid metabolic process and oxygen transport, suggesting alterations in metabolic and translational regulation, and cellular oxygen-handling capacity (Figure 3N). In AVC cardiomyocytes, enriched terms included chromosome segregation and DNA replication, consistent with altered proliferation-associated programs (Figure 3O). Together, these findings indicate that Tax1bp3 deficiency induces early, region-specific molecular defects in cardiomyocytes that likely precede and contribute to the ARVC-related pathological phenotype observed in mice after birth.

### Chamber-specific defective proliferation and elevated apoptosis drive RV dilation and non-compaction in Tax1bp3 knock out heart

We next assessed cell-cycle dynamics in cardiomyocytes using E13.5 scRNA-seq data. Compared with controls, the overall cardiomyocytes from cKO hearts exhibited marked downregulation of multiple cell proliferation markers including Ccnb1, Cdk2, Ndc80, Pcna and Mki67, accompanied by a significant increase in apoptosis scores (Figure 4A, B). Given that extensive region-specific infiltration of immune cells into the myocardium may lead to increased cell death, we next assessed apoptosis by TUNEL staining. Abundant apoptotic cells were detected in the cKO myocardium at E16.5, particularly in the RV near the OFT, whereas such signals were rarely observed in control littermates (Figure 4C). To further characterize the regional specificity of the proliferative defect, EdU incorporation at E16.5 demonstrated a significant reduction in proliferating cardiomyocytes in cKO hearts. This defect was regionally restricted, with the most pronounced decrease observed in the RV and IVS, while the LV remained largely unaffected (Figure 4 D, E). Histological analysis at E16.5 revealed reduced ventricular wall expansion in cKO embryos, evidenced by thinning of the compact myocardium (Figure 4 F, G). These findings demonstrate that Tax1bp3 is required to sustain region-specific cardiomyocyte proliferation, and its loss leads to impaired ventricular wall maturation. Collectively, these data identify Tax1bp3 as a critical regulator of embryonic myocardial growth. Its deficiency suppresses proliferation-associated programs, most prominently in the right ventricle, while simultaneously promoting aberrant apoptosis, thereby contributing to impaired myocardial development.

**Figure 4.**
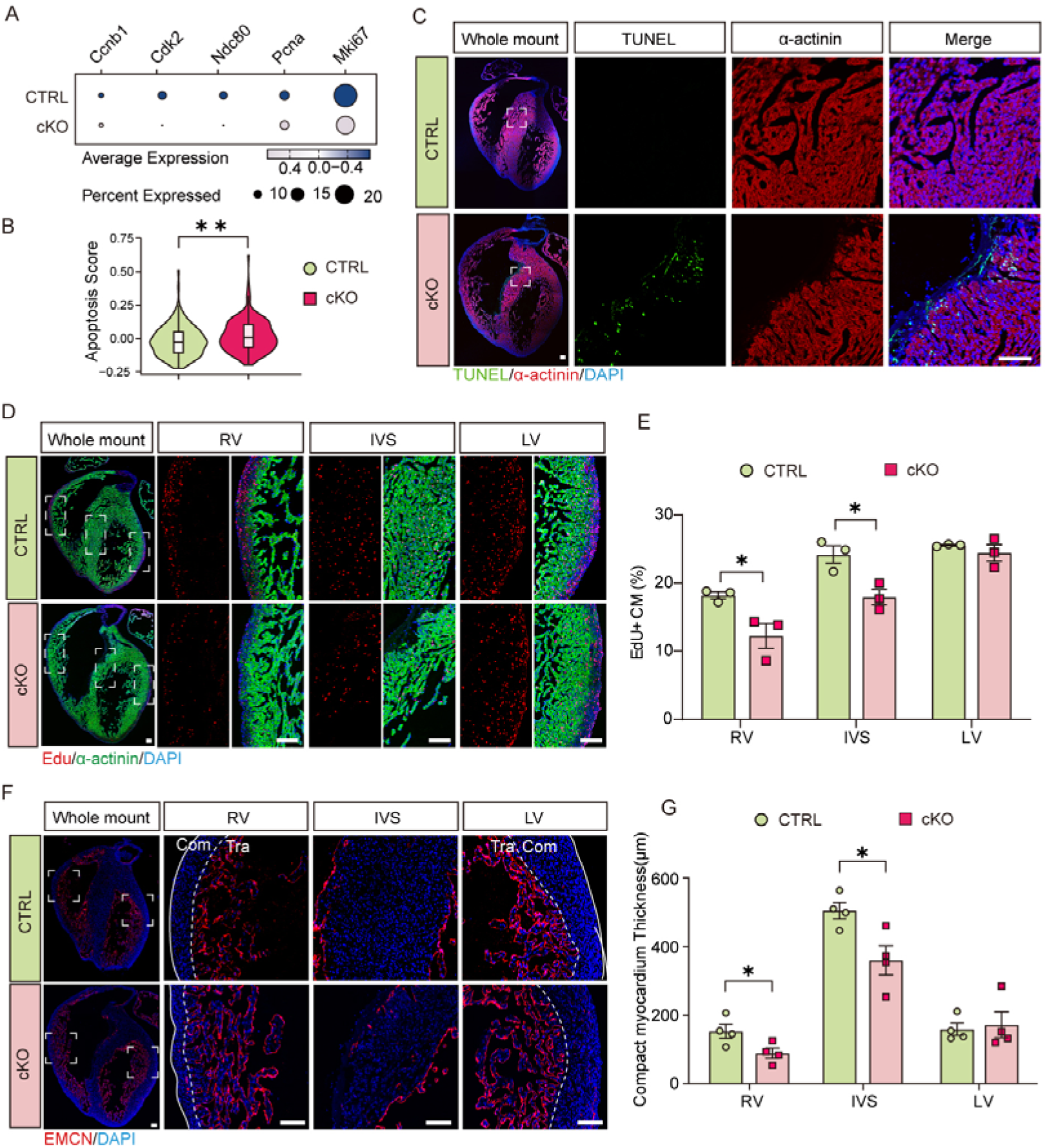
Tax1bp3 deficiency impairs chamber-specific cardiomyocyte proliferation and apoptosis in the heart. **(A)** Dot plot showing cell-cycle gene expression in right ventricular cardiomyocytes from CTRL and cKO hearts. **(B)** Apoptosis score in right ventricular cardiomyocytes from CTRL and cKO hearts, calculated using the expression of apoptosis-related genes. **(C)** Representative TUNEL staining (green) co-stained with α-actinin (red) in E16.5 heart sections from CTRL and cKO mice. Nuclei were counterstained with DAPI (blue). **(D-E)** Representative immunofluorescence images **(D)** and quantification of EdU-positive cardiomyocytes in the RV, IVS, and LV of E16.5 heart sections **(E)** from CTRL and cKO mice. Sections were stained for EdU (red), α-actinin (green), and DAPI (blue) (n=3 mice per group). **(F-G)** Representative immunofluorescence images of EMCN (red) (F) and quantification of compact myocardium thickness in the RV, IVS and LV of E16.5 heart sections (G) from CTRL and cKO mice (n=4 mice per group). Data are presented as mean ± SEM. *P < 0.05, **P < 0.01, versus CTRL. Scale bars = 100 µm.

### TAX1BP3 maintains intercalated disc proteins stability by regulating the polyubiquitination of membrane associated components

To elucidate the molecular mechanisms underlying ARVC induced by Tax1bp3 deficiency, we isolated E16.5 hearts and purified tdTomato-positive cardiomyocytes by fluorescence-activated cell sorting (FACS) for transcriptomic profiling (Figure 5A, Figure S8). Despite the pronounced structural abnormalities observed in cKO hearts, the mRNA expression levels of major ARVC associated genes encoding intercalated disc and desmosomal components—including Tmem43, Dsc2, Pkp2, Ctnnb1, Ctnna1, Jup, Cdh2, Gja1, Des, Dsp, and Flnc—remained largely unchanged in TAX1BP3-deficient cardiomyocytes (Figure 5B). In contrast, western blot analysis of primary cardiomyocytes isolated from Tax1bp3 floxed mice and infected with Adeno-Cre virus revealed a marked reduction in the protein levels of key junctional components, including N-cadherin (Cdh2), junction plakoglobin (Jup), and connexin 43 (Gja1) (Figure 5C–G), compared to Ad-LacZ controls. Similar findings were further confirmed in the hearts of Tax1bp3 cKO mice (Figure S9). Consistent with these findings, immunofluorescence staining of heart sections demonstrated a substantial loss and structural disorganization of intercalated discs in cKO cardiomyocytes (Figure 5H). These results suggest that TAX1BP3 plays a critical role in maintaining the stability of intercalated disc components at the protein level.

**Figure 5.**
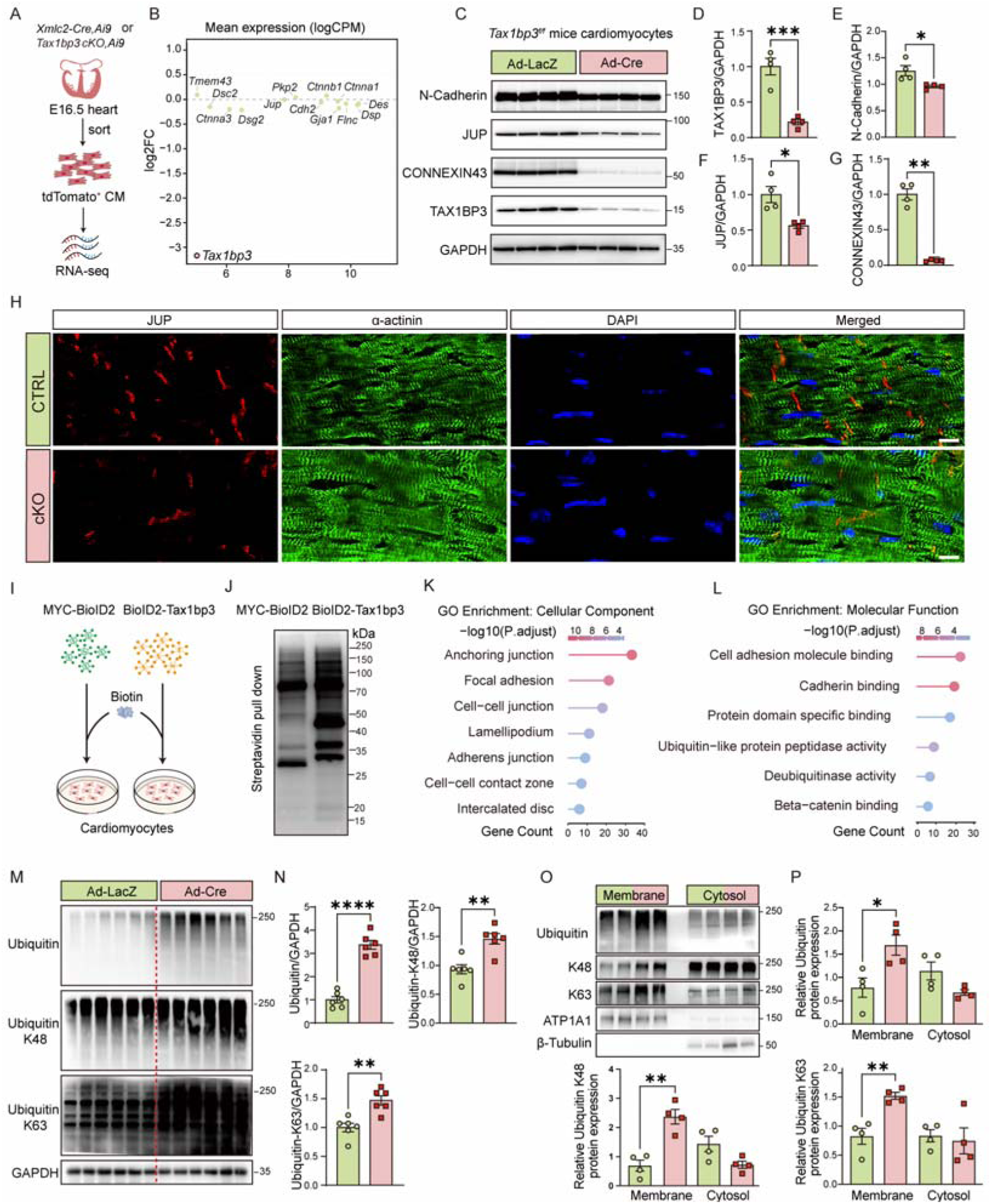
TAX1BP3 maintains intercalated disc protein stability by modulating the ubiquitination of membrane component proteins. **(A)** Schematic representation of the experimental design for sorting E16.5 tdTomato-positive cardiomyocytes via FACS from control and Tax1bp3 cKO mice for RNA-sequencing. **(B)** Scatter plot showing the transcriptomic changes of major intercalated disc and desmosome-related genes. **(C–G)** Representative western blots (C) and quantitative analysis of TAX1BP3 (D), N-Cadherin (E), JUP (F), and CONNEXIN43 (G) protein levels in primary Tax1bp3^f/f^ cardiomyocytes infected with Ad-LacZ or Ad-Cre viruses (n = 4 for each group). **(H)** Representative immunofluorescence images of JUP (red) and α-actinin (green) in control and Tax1bp3 cKO myocardium. Nuclei were stained with DAPI (blue). Scale bars=100μm. **(I-J)** Schematic overview of the BioID2 proximity labeling assay (I) and the corresponding streptavidin pull-down followed by protein staining (J) to identify TAX1BP3 interacting proteins in cardiomyocytes. **(K–L)** GO enrichment analysis of the identified TAX1BP3 interacting partners, categorized by Cellular Component (K) and Molecular Function (L). **(M–N)** Representative western blots (M) and quantification (N) of total ubiquitin, K48-linked ubiquitin, and K63-linked ubiquitin in Ad-LacZ and Ad-Cre treated cardiomyocytes (n = 6 for each group). **(O–P)** Subcellular fractionation assays showing representative western blots (O) and quantification (P) of total ubiquitin, K48-linked, and K63-linked ubiquitin in the membrane and cytosol fractions (n = 4 for each group). ATP1A1 and β-Tubulin serve as markers for the membrane and cytosol fractions, respectively. Data are presented as mean ± SEM. Statistical significance was determined using the unpaired two-tailed Student’s t-test. * P < 0.05, ** P < 0.01, *** P < 0.001, **** P < 0.0001.

To further investigate the underlying mechanism, we mapped the proximal protein interaction network of TAX1BP3 using the BioID2 proximity-labeling system(24–26) (Figure 5I, J). GO analysis of TAX1BP3-interacting proteins revealed significant enrichment in cellular components associated with anchoring junctions and focal adhesions, but not desmosomal complexes, which are traditionally implicated in ARVC pathogenesis (Figure 5K). Notably, molecular function analysis highlighted enrichment in ubiquitin-like protein peptidase and deubiquitinase activities (Figure 5L), suggesting that TAX1BP3 may regulate local ubiquitin-dependent proteostasis at membrane-associated junctional complexes. To test this hypothesis, we examined the ubiquitination landscape following deletion of TAX1BP3. Loss of TAX1BP3 resulted in a pronounced accumulation of total ubiquitinated proteins, including both K48 and K63-linked ubiquitin chains in Ad-Cre-treated cardiomyocytes, indicating impaired ubiquitin-dependent protein degradation (Figure 5M-N). Importantly, subcellular fractionation revealed that this aberrant ubiquitin accumulation was predominantly enriched in the membrane fraction, while the cytosolic fraction remained largely unaffected (Figure 5O, P, Figure S10). Collectively, these findings indicate that Tax1bp3 functions as a component of anchoring junction-associated complexes, particularly adherens junctions, and is essential for maintaining intercalated disc protein stability and structural integrity, likely through regulation of localized ubiquitin-dependent proteostasis.

### TAX1BP3 scaffolds BRCC3 to promote IASPP deubiquitination and stabilization at the intercalated disc

Considering that TAX1BP3-interacting proteins in cardiomyocytes were predominantly enriched in junction-associated proteins, we next examined the subcellular localization of TAX1BP3 in the myocardium. Immunofluorescence staining demonstrated that TAX1BP3 localized to the intercalated disc, although its distribution was not exclusively restricted to this structure (Figure 6A). To identify specific substrates involved in TAX1BP3-mediated regulation of intercalated disc protein stability, we interrogated TAX1BP3 BioID2 mass spectrometry dataset for candidate junction-associated proteins. Interactome profiling revealed significant enrichment of key intercalated disc and junctional proteins, including CDH2 and CTNNB1 (Figure 6B). However, canonical desmosomal components including DSG2, PKP2, DSP, and DSC2, were not prominently detected in the TAX1BP3 interactome (Figure 6 C, D).

**Figure 6.**
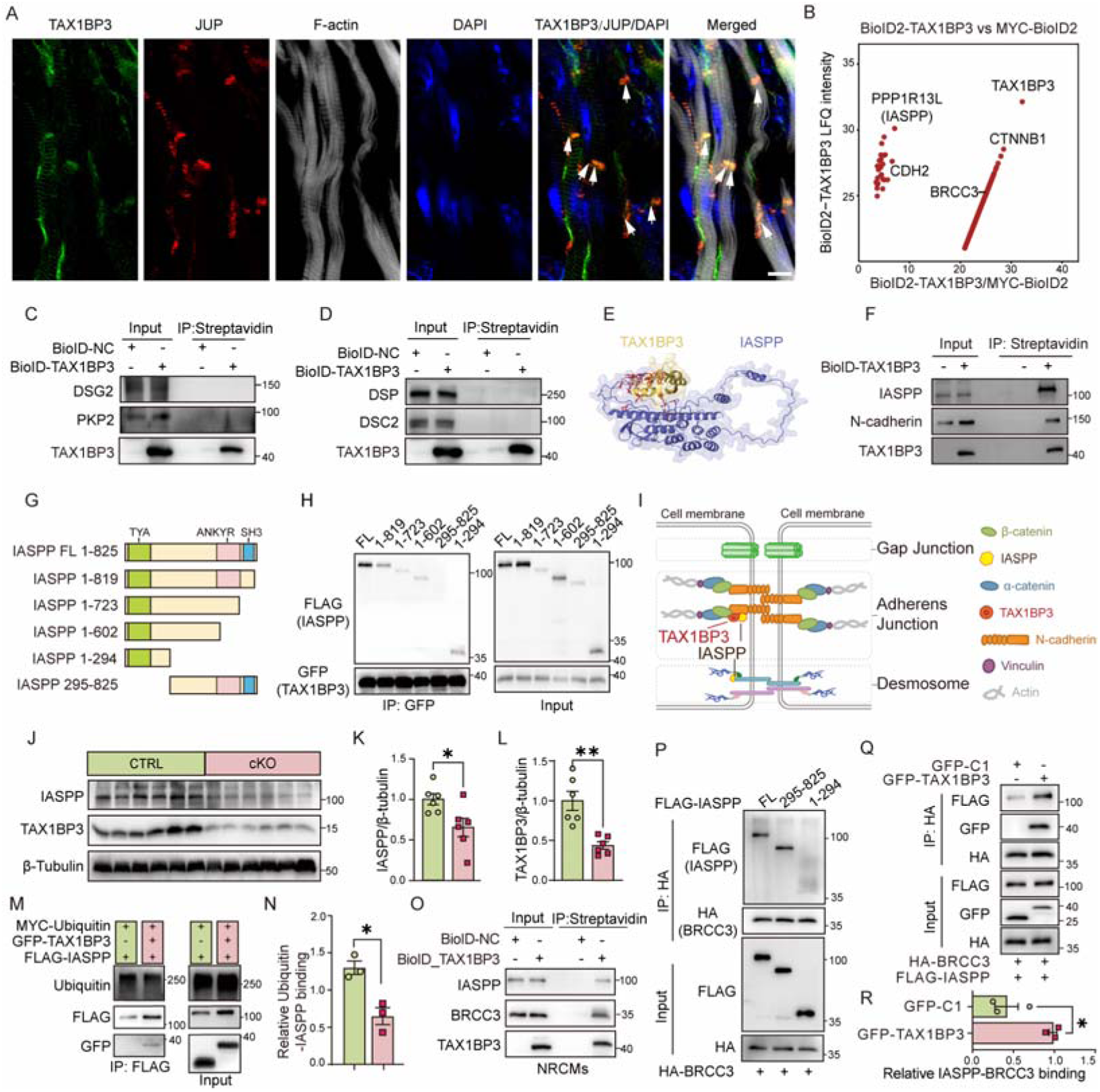
TAX1BP3 acts as a scaffold to recruit BRCC3 for IASPP deubiquitination and stabilization. **(A)** Representative immunofluorescence images demonstrating the colocalization of TAX1BP3 (green) with plakoglobin (JUP, red) at the intercalated disc (arrowheads) in adult cardiomyocytes. F-actin is stained grey, and nuclei are counterstained with DAPI (blue). Scale bar = 10 μm. **(B)** Proximity-labeling proteomics comparing BioID2-TAX1BP3 with MYC-BioID2 control identifies candidate TAX1BP3-associated proteins, including PPP1R13L (IASPP) and BRCC3. **(C and D)** Streptavidin pull-down assays measuring the association of BioID-TAX1BP3 with desmosomal proteins DSG2 and PKP2 (C), and DSP and DSC2 (D). **(E)** Predicted structural model of the TAX1BP3–IASPP complex. **(F)** Streptavidin pull-down assay confirming the interaction of BioID-TAX1BP3 with IASPP and N-cadherin. **(G)** Schematic representation of full-length (FL) and truncated IASPP constructs. **(H)** Co-IP assay mapping the TAX1BP3-interaction domain on iASPP to its N-terminus (amino acids 1-294). **(I)** Schematic model illustrating TAX1BP3 localizing to the intercalated disc and interacting with IASPP. **(J–L)** Immunoblot analysis (J) and quantification of iASPP (K) and TAX1BP3 (L) protein expression in CTRL and Tax1bp3 cKO hearts (n=6 mice per group). **(M)** Streptavidin pull-down assay verifying the complex formation among BioID-TAX1BP3, iASPP, and BRCC3 in NRCMs. **(N and O)** In vivo ubiquitination assay (N) and quantification (O) demonstrating that GFP-TAX1BP3 overexpression significantly reduces the polyubiquitination of FLAG-IASPP (n = 3 for each group). **(P)** Co-IP assay mapping the BRCC3-interaction domain on IASPP to amino acids 295–825. (Q and R) Co-IP assay (Q) and quantification (R) demonstrating that the presence of GFP-TAX1BP3 enhances the interaction between HA-BRCC3 and FLAG-IASPP (n = 3 for each group). Data are presented as mean ± SEM. Statistical significance was determined using the unpaired 2-tailed Student’s t test. *P < 0.05, **P < 0.01.

Among these high-confidence candidates, PPP1R13L, which encodes the IASPP protein, has been previously implicated in mechanical junction organization and the pathogenesis of ARVC(27, 28). We therefore prioritized IASPP for further investigation. Protein–protein docking simulations predicted a direct structural interface between TAX1BP3 and IASPP (Figure 6E). Streptavidin pull-down assays using BioID2-TAX1BP3 confirmed its association with endogenous IASPP and N-cadherin, further supporting the involvement of TAX1BP3 in junctional protein complexes (Figure 6F). To define the interaction in greater detail, we generated IASPP truncation mutants spanning its N- and C-terminal regions (Figure 6G). Co-IP analysis demonstrated that the N-terminal region of IASPP (amino acids 1–294) was sufficient to mediate binding to TAX1BP3, whereas the C-terminal region (amino acids 295–825) failed to interact (Figure 6H). To place this interaction in structural context, we generated a schematic model illustrating the proposed spatial distribution of TAX1BP3 and IASPP across distinct junctional domains within the intercalated disc (Figure 6I). Notably, deletion of Tax1bp3 resulted in a marked reduction in IASPP protein abundance in the myocardium (Figure 6J-L), indicating that TAX1BP3 is required to maintain IASPP stability. Consistently, overexpression of TAX1BP3 significantly reduced the polyubiquitination of IASPP (Figure 6 M, N). Together, these findings suggest that TAX1BP3 protects IASPP from excessive polyubiquitination, thereby promoting its stability. Given that TAX1BP3 lacks intrinsic ubiquitin-modifying enzymatic activity, we hypothesized that it may function as a scaffold to recruit key ubiquitination-related enzymes to IASPP. We therefore focused on BRCC3, which emerged as a high-confidence TAX1BP3-interacting protein in our mass spectrometry dataset. BRCC3 is a deubiquitinase that regulates protein polyubiquitination, thereby modulating the activity and stability of its substrate proteins(29). Streptavidin pull-down confirmed TAX1BP3 could interact with both IASPP and BRCC3 (Figure 6 O). We then validated an endogenous interaction between IASPP and BRCC3 in mouse heart tissue (Figure. S11A). Co-IP assays in both neonatal rat cardiomyocytes (NRCMs) and HEK293T cells further validated the physical association among TAX1BP3, IASPP, and BRCC3 (Figure. S11 B-D). Domain-mapping analysis revealed that TAX1BP3 binds to the N-terminal region of IASPP, whereas BRCC3 specifically associates with the C-terminal domain (amino acids 295–825) (Figure. 6P), indicating that TAX1BP3 functions as a scaffold to stabilize the BRCC3–IASPP complex rather than acting as a competitive inhibitor. Consistently, the presence of TAX1BP3 significantly enhanced the interaction between BRCC3 and IASPP (Figure. 6Q, R). Collectively, these findings support a model in which TAX1BP3 acts as a molecular scaffold at the intercalated disc, bridging IASPP with BRCC3, thereby facilitating IASPP deubiquitination and stabilizing junctional architecture in cardiomyocytes.

### TAX1BP3 I33T represents a loss of function, disease causing mutation in ARVC

To investigate the in vivo pathological effects of the cardiomyopathy-associated TAX1BP3 I33T variant, we generated a precision knock-in (KI) mouse carrying the corresponding c.98T>C substitution in exon 2 (Figure 7A). We next assessed whether the disease-associated missense mutation is sufficient to recapitulate the cardiac abnormalities observed in the setting of Tax1bp3 deficiency. Echocardiographic analysis revealed that I33T^m/m^ mice developed prominent RV dilation, as evidenced by increased RV internal dimensions, whereas LV chamber dimensions and systolic performance, including LVEF and LVFS, remained largely preserved (Figure 7B, C). Consistently, gross anatomical examination showed evident enlargement of the RV in I33T^m/m^ mice. Histopathological analysis further demonstrated RV-predominant fibrosis (Figure 7D), a characteristic pathological feature closely resembling that seen in ARVC. In addition to these structural abnormalities, I33T^m/m^ mice also developed electrical disturbances. Surface electrocardiographic recordings revealed QRS complex widening together with frequent PVCs (Figure 7E, F). Isoproterenol stimulation further exacerbated the arrhythmic phenotype, resulting in a markedly increased incidence of PVCs (Figure 7G, H). Importantly, the burden of spontaneous PVCs increased progressively and became more frequent elevated by 16 weeks of age, indicating impaired ventricular conduction and increased arrhythmogenic susceptibility (Figure S12). Collectively, these in vivo phenotypes establish that the TAX1BP3 I33T is sufficient to drive a RV-dominant cardiomyopathic phenotype with both structural and electrophysiological features reminiscent of ARVC. Protein turnover analysis revealed that the I33T mutant exhibited a shortened half-life and underwent more rapid degradation (Figure 7I, J). Consistently, TAX1BP3 protein abundance was markedly reduced in the hearts of I33T mutant mice. Notably, this mutation-associated loss of TAX1BP3 was accompanied by a corresponding decrease in IASPP protein levels, an increase in polyubiquitination levels, and a pronounced decrease in the abundance of key intercalated disc junctional proteins (Figure 7K, L, Figure S13). Taken together, these findings demonstrate that the I33T mutation is a loss-of-function mutation that destabilizes TAX1BP3, thereby perturbing junctional protein homeostasis and recapitulating key features of ARVC.

**Figure 7.**
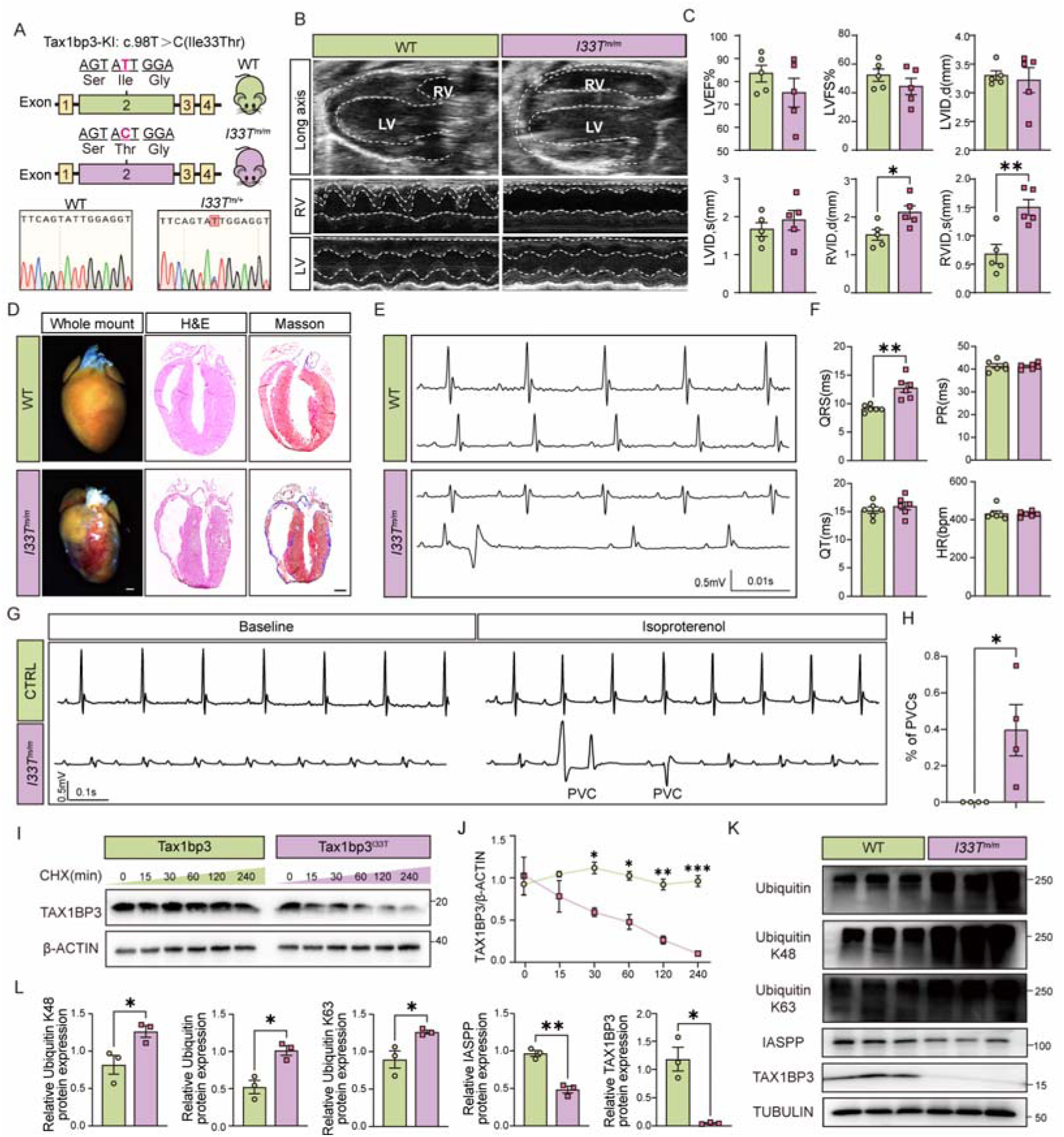
The pathogenic I33T mutation destabilizes TAX1BP3 and phenocopies ARVC in mice. **(A)** Strategy for generating the Tax1bp3-I33T KI mouse model. Sanger sequencing chromatograms confirmed the c.98T>C (Ile33Thr) mutation in Tax1bp3 I33T^m/m^ mice. **(B and C)** Representative echocardiographic images (B) and quantitative analysis (C) of LV and RV structural and functional parameters, including LVEF, LVFS, and LV/RV internal dimensions at diastole (d) and systole (s), in WT and Tax1bp3 I33T^m/m^ mice (n=5 mice per group). **(D)** Representative images of whole-mount hearts, hematoxylin and eosin-stained sections, and Masson’s trichrome-stained sections showing RV enlargement and RV-specific fibrosis (blue) in Tax1bp3 I33T^m/m^ mice. Scale bars, 100 μm. **(E and F)** Representative surface ECG tracings (E) and quantification of conduction parameters (F) in WT and Tax1bp3 I33T^m/m^ mice (n=6 mice per group). (**G and H**) Representative ECG of WT and I33Tm/m mice after stimulation with isoproterenol (2mg/kg body weight i.p.) for 5 min. Scale bars, vertical, 0.5 mV; horizontal, 0.1s (G). Percent PVCs (% PVCs), respectively, obtained from the entire 5-minute ECG recording for each mouse after isoproterenol stimulation (H). **(I and J)** Cycloheximide (CHX) chase assay showing representative immunoblots (I) and quantification of degradation kinetics (J), demonstrating that the I33T mutant protein is degraded more rapidly than WT TAX1BP3 (n=3). **(K and L)** Representative immunoblots (K) and quantification (L) of total ubiquitin, K48-linked ubiquitin, K63-linked ubiquitin, IASPP, and TAX1BP3 in heart tissue from WT and Tax1bp3 I33T^m/m^ mice (n=3 mice per group). Tubulin was used as the loading control. Data are presented as mean ± SEM. Statistical significance was determined using an unpaired 2-tailed Student’s t test. *P<0.05, **P<0.01.

## Discussion

Sudden cardiac death represents a major threat to human health, and ARVC is a critical cause of cardiac arrest, particularly in young individuals and athletes(1, 3). The structural and functional integrity of the intercalated discs is essential for coordinated mechanical coupling and electrical signal propagation between cardiomyocytes, with desmosomes serving as a central anchoring platform linking intermediate filaments to cell–cell junctions(10). Maintenance of desmosomal complex homeostasis is therefore critical for preserving intercalated disc integrity. Accordingly, pathogenic variants in core desmosomal components, including DSP, DSG2, DSC2, PKG, and PKP2, are well established drivers of ARVC, supporting its classification as a desmosomal disease(7, 11, 30).

Here, using both knockout and knock-in mouse models, we provide compelling evidence identifying TAX1BP3 as a previously unrecognized, noncanonical desmosomal regulator essential for ARVC development. Recent studies have reported genetic alterations in ARVC patients, including a ∼242 kb deletion encompassing the entire TAX1BP3 locus and a hemizygous missense variant (c.233T>C, p.M78T). Functional analyses using patient-derived iPSC-CMs carrying biallelic variants demonstrated lipid accumulation and sarcoplasmic reticulum (SR) Ca² leak. However, inducible cardiomyocyte-specific Tax1bp3 knockout mice failed to recapitulate classical ARVC phenotypes, including right ventricular dysfunction and fibrofatty myocardial replacement(17). In contrast, in the present study, we generated constitutive cardiomyocyte-specific Tax1bp3 deletion models using the Xmlc2-Cre and cTnT-Cre mouse lines, which mediate Cre recombination in early developing cardiomyocytes. These mice developed a rapidly progressive ARVC-like phenotype evident as early as postnatal day 1. The striking difference between inducible adult deletion and constitutive developmental cardiomyocyte-specific deletion strongly suggests that the timing of TAX1BP3 loss is a critical determinant of disease manifestation. Specifically, loss of TAX1BP3 during cardiac development is sufficient to initiate ARVC pathogenesis. These findings highlight a developmental requirement for TAX1BP3 in intercalated disc assembly and support the concept that early defects in junctional organization may represent an initiating event in TAX1BP3-associated ARVC. One notable feature of the TAX1BP3 cKO model is the early onset of pathological changes, which become evident at postnatal day 1, whereas ARVC in patients typically manifests during adolescence or adulthood. Although the pathological changes in TAX1BP3 cKO mice emerge earlier than those typically observed in patients with ARVC, this difference likely reflects the critical role of TAX1BP3 in maintaining postnatal right ventricular structure and electrical stability. The persistence of structural and electrical abnormalities into young adulthood supports the pathological relevance of the phenotype. Accordingly, we interpret the early onset as evidence that TAX1BP3 is required for establishing and maintaining RV function and electrical homeostasis, thereby providing mechanistic insight into its role in ARVC-related pathogenesis. Importantly, we further establish the pathogenic relevance of TAX1BP3 through a knock-in mouse model harboring the TAX1BP3 I33T mutation variant. Although previously linked to cardiomyopathy, its role in ARVC has not been defined. Our in vivo data demonstrate that this mutation is sufficient to induce ARVC-like phenotypes, thereby broadening the clinical and genetic spectrum of TAX1BP3-associated cardiac disease and reinforcing its causal role in ARVC pathogenesis.

TAX1BP3 is a PDZ domain–containing protein of 124 amino acids that has been reported to interact with β-catenin and negatively regulate Wnt/β-catenin signaling. β-Catenin performs dual and context-dependent roles: in addition to serving as a transcriptional co-activator in the nucleus, it is an essential structural component of adherens junctions at the intercalated disc. Consistent with previous reports, our study found TAX1BP3 significantly suppressed β-catenin-dependent transcription (Figure S14 A). Unexpectedly, Tax1bp3 deficiency or I33T mutant resulted in a coordinated reduction of β-catenin and multiple intercalated disc proteins, indicating destabilization of the junctional complex (Figure 5C, Figure S9, S13, Figure S14 B-E). We therefore speculate that the decrease in β-catenin protein reflects impaired protein stability or retention at the intercalated disc, which masks or outweighs the previously reported inhibitory effect of TAX1BP3 on β-catenin transcriptional activity. These findings suggest that, in cardiomyocytes, TAX1BP3 primarily functions to preserve the integrity and stability of the intercalated disc, and that the loss of β-catenin protein is likely secondary to disruption of the junctional complex.

Wnt/β-catenin signaling is essential for the patterning and expansion of second heart field (SHF) derivatives(31–33). Previous studies have shown that inactivation of β-catenin in the SHF leads to severe defects in early cardiac development, particularly impaired RV formation(31). Moreover, the interplay between Wnt and BMP signaling has been demonstrated to be critical for SHF development. Consistent with these findings, our single-cell transcriptomic analysis revealed that cardiomyocyte-specific deletion of TAX1BP3 preferentially affects RV and OFT cardiomyocytes, resulting in their marked reduction. Pathway enrichment analyses of differential gene expression across cardiomyocyte subpopulations further reveal significant perturbations in Wnt and BMP signaling. These results suggest that TAX1BP3 may play a crucial role in early cardiac development, particularly in regulating SHF-derived lineages. Future studies using SHF-specific Cre drivers, such as Mef2c-Cre and Isl1-Cre, will be required to further elucidate the role and underlying mechanisms of TAX1BP3 in SHF development.

Our BioID2-based proximity proteomic analysis in cardiomyocytes indicated β-catenin as a prominent binding partner of TAX1BP3. In addition, spatial network analysis revealed that the TAX1BP3 interactome is predominantly enriched at cell–cell junctions, particularly involving numerous adherens junction proteins. Notably, proteins associated with desmosomal components classically linked to ARVC, were not prominently represented. Functional enrichment analysis of TAX1BP3-associated proteins indicated significant enrichment in pathways related to cell adhesion and deubiquitinase activity, suggesting a role for TAX1BP3 in regulating protein stability at junctional compartments. Among these candidates, IASPP emerged as a high-confidence interactor with robust expression in cardiomyocytes. Previous studies have identified IASPP as a risk gene for cardiocutaneous syndromes, and cardiomyocyte-specific knockout of IASPP leads to early-onset ARVC, characterized by pathological features such as fibrofatty replacement, closely phenocopying the phenotype observed in our model(27, 28, 34). IASPP has been shown to regulate desmosomal integrity at cell–cell junctions and functions as an inhibitor of p53-mediated transcription in the nucleus, thereby modulating cell cycle progression and apoptosis(35, 36). Consistent with this, we demonstrate that TAX1BP3 forms a complex with IASPP and the deubiquitinase BRCC3, thereby stabilizing IASPP protein in a BRCC3-dependent manner, thereby exerting region-specific effects on cardiomyocyte proliferation and apoptosis.

Interestingly, fibrofatty infiltration in the myocardium of TAX1BP3-deficient mice also exhibited positive Von Kossa staining, indicating the presence of ectopic calcification. In contrast to vascular calcification, where VSMCs actively undergo osteogenic transdifferentiation, myocardial calcification in this context is more consistent with a passive mineral deposition process driven alterations in the local microenvironment following cardiomyocyte death. Given that cardiomyocytes are terminally differentiated, their capacity to adopt an osteogenic-like phenotype is likely limited. Our scRNA Seq data revealed a marked accumulation of SPP1 monocyte/macrophage populations in TAX1BP3 cardiomyocyte-specific knockout hearts, which may contribute to this process by promoting inflammatory remodeling and facilitating localized calcification in regions of injury secondary to cardiomyocyte loss. Nevertheless, we cannot fully exclude the possibility that TAX1BP3 deficiency in cardiomyocytes exerts paracrine effects that induce osteogenic differentiation in neighboring fibroblasts or VSMCs. Elucidating non–cell-autonomous effects and their contribution to myocardial calcification warrants further investigation in future studies.

Altogether, our study identifies TAX1BP3 as a noncanonical regulator of intercalated disc homeostasis that links adherens junction associated signaling to desmosomal integrity through control of protein stability. We demonstrate that the TAX1BP3–IASPP–BRCC3 axis emerges as a previously unrecognized pathway that safeguards junctional protein turnover. These findings expand the current paradigm of ARVC pathogenesis beyond classical desmosomal gene mutations, highlighting TAX1BP3 as a potential target for early diagnosis and therapeutic intervention in patients aimed at preventing sudden cardiac death.

## Acknowledgments

The authors are grateful to professor Ju Chen from University of California San Diego for generously supplying the Tax1bp3^f/f^ mice. The authors are grateful to Dr Qicai Liu and Dr Huafang Sheng from Zhujiang Hospital, Southern Medical University for their invaluable technical assistance.

## Author contributions

CL, HY, FJ, KOY, WJG and JY conceptualized the study, and wrote the manuscript. WJG, JY, ML and YX developed the methodology, performed the experiments and analyzed the data. WG, XF and HS assisted with the experiments. XW, YL, SX, LL, HZ, FL, and TW provided valuable suggestions. XW, YL, SX, FL contributed to reviewing and editing the manuscript.

## Supplemental Material

Expanded Materials and Methods

Supplemental Tables S1-S4

Supplemental Figures S1-S14

