## Supplementary Materials for "Identification of TAX1BP3 as an essential regulator of junctional complexes required for right ventricular development and arrhythmogenic cardiomyopathy"

### Materials and methods

#### Experimental animals.

All experimental procedures were reviewed and approved by the animal research ethics committee of the Zhujiang Hospital of Southern Medical University (LAEC-2021-118) and were performed in accordance with the regulations of the Guide for the Care and Use of Laboratory Animals issued by the Ministry of Science and Technology of China.

$Tax1bp3^{f/f}$ (Tax1bp3 floxed) mice were purchased from The Jackson Laboratory (The Jackson Laboratory, strain 036219). Xmlc2-Cre mice and cTnT-Cre mice were kindly provided by Ju Chen from the University of California San Diego. Cardiac-specific Tax1bp3 knockout mice (cKO) were created by crossing $Tax1bp3^{f/f}$ mice with Xmlc2-Cre (Figure 1A) or cTnT-Cre mice (Supplemental Figure S2A). The Ai9 tdTomato reporter mice were purchased from The Jackson Laboratory (The Jackson Laboratory, strain 007909). I33T knock-in mice were generated on a C57BL/6J background using the homologous recombination-based strategy outlined in Figure 7A by Shanghai Model Organisms Center, Inc. Genomic DNA was extracted from mouse tails. Purified DNA was subjected to polymerase chain reaction (PCR) analysis. Genotyping primers are listed in Supplemental Table S4.

Both male and female mice were used for all studies. Environmental controls were set to maintain a temperature of 21–23 °C with a relative humidity of 45–55%. Temperature and humidity were monitored and a 12 h–12 h light–dark cycle was maintained, alternating at 8:00 and 20:00.

#### Cell culture and treatment

Neonatal mouse cardiomyocyte cells (NMCMs) were isolated from P1 mice as we described previously[1]. The isolated NMCMs were collected and incubated in 75% Dulbecco's Modified Eagle Medium (C11995500BT, Gibco) and 25% M-199 (KGL1401-500, KeyGEN) supplemented with 5% fetal bovine serum (10099141, Gibco), 10% horse serum (C2510-0500, BI), 1% Penicillin-Streptomycin (C3420-0100, VivaCell), 1% HEPES (25-060-Cl, Corning) and 1% glutamine (5050061,Gibco).

For Neonatal Rat cardiomyocyte cells (NRCMs), P1 pups’ hearts were rapidly excised, minced into 1mm^$^3$ fragments, and digested with 0.25% trypsin without $Ca^{2+}$ at 4°C overnight. The pre-digested tissues were further dissociated with 160U/mL collagenase in a shaking water bath at 37°C for 10 minutes. The resulting cell suspension was collected and neutralized with DMEM supplemented with 10% FBS. To enrich the cardiomyocyte fraction, the cells were subjected to differential attachment for 90 min at 37 °C, allowing fibroblasts to adhere to the culture dish. The unattached NRCMs were then seeded onto collagen-coated plates and cultured in DMEM containing 0.1 mM BrdU to inhibit residual fibroblast proliferation.

HEK293T cells were cultured in DMEM supplement with 10% FBS, and 1% Penicillin-Streptomycin at 37 °C in a humidified incubator with 5% $CO_2$. To inhibit de novo protein synthesis, cells were treated with Cycloheximide (CHX) at a final concentration of 10μg/mL for the indicated durations (0,15,30,60,120,240 minutes).

### Plasmids DNA constructs and transfection

The recombinant plasmids were constructed using both traditional restriction digestion-ligation and homologous recombination methods. The target gene fragments and linearized vectors were generatd by PCR using high-fidelity DNA polymerase (P510, Vazyme). The vectors and inserts were digested with specific restriction endonucleases (HindIII and BamHI). The digested products were purified and then ligated using the In-Fusion®HD Cloning Plus (638909, Takara) according to the manufacturer’s instructions. For homologous recombination, fragments containing 20 bp overlapping ends, were assembled using a multi-fragment assembly kit (E2611L, NEB) according to the manufacturer’s instructions. The corresponding primer sequences are provided in Supplemental Table S3. The adenoviruses used in this paper were purchased from Genechem (Shanghai, China) and OBiO Technology (Shanghai, China).

HEK293T cells cultured in 6-well plates or 60 mm plates were transfected with plasmids using Lipofectamine 3000 Transfection Reagent (L3000015, Invitrogen) and Opti-MEM™ I Reduced Serum Medium (31985070, Gibco) according to the manufacturer’s protocol for 48 hours.

### Total protein extraction and western blot analysis

Total proteins were extracted from both harvested cells and fresh heart samples using RIPA lysis buffer (P0013, Beyotime) supplemented with 1% protease inhibitor cocktails (539131, Merck Millipore).

Briefly, for cultured cells, the cell pellets were washed with ice-cold PBS and lysed on ice for 30 min. For heart samples, 50 mg of tissue was homogenized in 1 mL of RIPA buffer using sonication. The lysates were then centrifuged at 12000 rpm for 15 min at 4 °C. The protein concentration of the supernatant was quantified using a BCA Protein Assay Kit (P0009, Beyotime) to quantitate sample protein content.

Equal amounts of protein were mixed with 5×SDS loading buffer and denatured at 100 °C for

10 min. Proteins were separated via 7.5%-12.5% SDS-PAGE (PG211, PG212, PG213, Epizyme) and transferred onto PVDF membranes (IPVH00010, Millipore). After blocking with 5% non-fat milk in TBST for 1h, the membranes were incubated with primary antibodies against overnight at 4 °C. Following three washes with TBST, membranes were incubated with HRP-conjugated secondary antibodies for 1h at room temperature. Protein bands were visualized using an enhanced chemiluminescence (ECL) kit (WBKLS0100, Millipore) and densitometrically analyzed using ImageJ software.

### Plasma membrane protein extraction

Plasma membrane proteins were isolated using the Membrane and Cytosol Protein Extraction Kit (P0033, Beyotime) according to the manufacturer’s instructions. Briefly, 100mg heart tissue was finely minced and homogenized in 1 mL of ice-cold Extraction Reagent A (supplemented with 1 mM PMSF) using a pre-cooled glass Dounce homogenizer for 30–50 strokes on ice. The homogenate was then incubated on ice for 15 min to ensure complete lysis. To remove connective tissue, nuclei, and intact cells, the crude lysate was centrifuged at 700g × 10 min at 4 °C. The resulting supernatant was collected and further centrifuged at 14,000g × 30 min at 4 °C; the supernatant from this step was harvested as the cytosolic fraction. The remaining pellet, containing the membrane fraction, was solubilized in Extraction Reagent B.

### Streptavidin pull-down and Immunoprecipitation

Total proteins were extracted from heart tissues, NRCMs or HEK293T cells using IP lysis buffer (P0013, Beyotime) supplemented with 1% protease inhibitor (539131, Merck Millipore) on ice. Heart lysates (1000μg) were incubated with 2μg BRCC3 antibody or IgG at 4 °C overnight with gentle rotation. The immune complexes were captured by incubating with 20μL of pre-washed rProtein A Magarose beads (KTSM1801, AlpaLifeBio) for 2h at 4 °C. For streptavidin pull-down, NRCMs transduced with BioID-NC or Bio-TAX1BP3, biotinylated proteins were isolated by incubating lysates with pre-washed Streptavidin magnetic beads (KTSM1348, AlpaLifeBio). NRCMs transduced with Ad-TAX1BP3 or Ad-Vector adenovirus for 48 hours and HEK293T cells were transfected with indicated plasmids. Lysates were incubated with Anti-HA Magnetic Beads (KTSM1363, AlpaLifeBio), Anti-GFP Magnetic Beads (KTSM1334, AlpaLifeBio) or Anti-Flag Magnetic Beads (KTSM1361, AlpaLifeBio) to the effect of TAX1BP3 on the interaction between IASPP and BRCC3. All beads were washed four times with lysis buffer and once with ice-cold PBS. Bound proteins were eluted by boiling in 2×SDS loading buffer, the immunoprecipitated were resolved by SDS-PAGE and probed with appropriate antibodies as indicated.

### Sample preparation for mass spectrometry analysis

Biotinylated proteins were enriched from protein extracts using streptavidin beads. Bead-bound complexes were washed twice with IP lysis buffer and three times with 50 mM ammonium bicarbonate (pH 8.0). Proteins were digested directly on-bead. Briefly, beads were resuspended in 8 M urea containing 50 mM ammonium bicarbonate, and disulfide bonds were reduced with 10 mM tris(2-carboxyethyl) phosphine (TCEP) at 30°C for 1 h, followed by alkylation with 30 mM iodoacetamide (IAA) at room temperature in the dark for 30 min. Urea was subsequently diluted to 1 M with 50 mM ammonium bicarbonate, and proteins were digested overnight using mass spectrometry-grade Trypsin/Lys-C mix (Promega). Peptides were collected after bead separation, and beads were further washed once with 50 mM ammonium bicarbonate to maximize peptide recovery. Samples were acidified with formic acid and desalted using AssayMap C18 cartridges on an Agilent AssayMap BRAVO platform. Cartridges were conditioned with 100% acetonitrile followed by 0.1% formic acid, washed with 0.1% formic acid, and peptides were eluted with 60% acetonitrile containing 0.1% formic acid. Eluates were dried in a SpeedVac concentrator prior to LC–MS/MS analysis. Peptide concentrations were quantified using a NanoDrop spectrophotometer (Thermo Fisher).

### Bioinformatics and Statistical Analysis of Proteomic Data

Downstream processing of the mass spectrometry data (proteinGroups) was performed in the R statistical environment using the tidyverse (2.0.0), DEP(1.32.0), and limma (3.66.0) packages. Contaminants, duplicate entries, and proteins lacking gene names were initially filtered out. In cases where multiple gene symbols mapped to a single protein group, only the primary gene symbol was retained.

Label-free quantification (LFQ) intensities were utilized to evaluate protein abundance. Data normalization was executed using the variance stabilizing normalization (VSN) method implemented in the DEP package. To handle missing valid values inherent to MS data, missing LFQ intensities were deterministically imputed by substituting them with a constant equivalent to 1/100 of the minimum detected intensity within each respective sample, simulating the limit of instrument detection.

Differential enrichment analysis between the BioID2-Tax1bp3 group and the MYC-BioID2 control group was conducted using the limma package[2]. Linear models were fitted, and empirical Bayes (eBayes) statistics were applied to assess statistical significance. Proteins were considered as significantly enriched interactors based on a threshold of P-value $< 0.05$ and an absolute log2 fold change $> 0.58$ (corresponding to a fold change $> 1.5$). Volcano plots were generated using ggplot2 for data visualization. For functional interpretation of the interactome, Gene Ontology (GO) enrichment analysis was performed, and terms with a Benjamini-Hochberg adjusted P-value $< 0.05$ were visualized as dot plots.

### 5-ethynyl-2’-deoxyuridine (EdU) labelling assay

Pregnant female mice were given intraperitoneal injection of 3mg/ml EdU (A10044, Invitrogen) 1 hour prior to embryo dissection. Edu positive cells of embryonic heart cryosections were detected with Click-iT™ EdU Cell Proliferation Kit for Imaging, Alexa Fluor™ 594 dye (C10339, Invitrogen) according to the manufacturer’s instructions, which was followed by primary and secondary antibody incubation per immunofluorescence procedures. Primary and secondary antibodies are listed in Supplemental Table S1. Immunofluorescence images were acquired using confocal microscopy (Leica DMi8).

### TUNEL assay

Embryonic heart cryosections were detected using the In Situ Cell Death Detection Kit, Fluorescein (11684795910, Roche) following the manufacturer's instructions. Briefly, sections were thawed at room temperature, fixed with 4% PFA for 20 min, and washed with PBS. The sections were then permeabilized with 0.1% Triton X-100 in 0.1% sodium citrate for 2 min on ice. For the TUNEL reaction, the sections were incubated with the TUNEL reaction mixture (TdT and fluorescein-dUTP) at 37 °C for 1 h in the dark. Nuclei were counterstained with DAPI (H-1200-10, Vector) for 5 min. Images were acquired using a confocal laser scanning microscope (Leica DMi8).

### Echocardiographic analysis

Echocardiography was performed as previously described[3]. Briefly, mice were placed on a warming cushion and anesthetized with 3% isoflurane and maintained at 1% isoflurane during the procedure. The VisualSonics, SonoSite FUJIFILM, Vevo 3100 ultrasound system with a linear transducer MX400 was used to capture the images. EF (ejection fraction), fractional shortening (FS), LV internal diameter at end-diastole (LVIDd), end-systole (LVIDs), LV end-diastolic posterior wall thickness (LVPWd), RV internal diameter at end-diastole (RVIDd) and end-systole (RVIDs) and Interventricular septal end-diastolic thickness (IVSD) were measured from the M-mode tracing.

### ECG analysis

Mice were anesthetized with 3% isoflurane and maintained at 1% isoflurane during the procedure. Subcutaneous needle electrodes were placed in a lead II configuration (right forelimb and left hindlimb, with a ground electrode on the right hindlimb). In vivo ECG signals were recorded from anesthetized rats (or mice) using a BIOPAC MP150 data acquisition system (BIOPAC Systems, Inc., Goleta, CA) and using AcqKnowledge software (Version 4.4, BIOPAC) to analyzed.

### Histology analysis

Mouse hearts were perfused in PBS and fixed with 4% paraformaldehyde. Fixed hearts were subjected to dehydration in 10%, 20% and 30% sucrose solutions. The hearts were subsequently embedded in OCT Tissue-Tek (Sakura) and sections were cut into 8 μm thickness. sections were stained with H&E, oil red O (G1015, Servicebio), Von kossa (G3282, Solarbio) and Masson’s trichrome (G1340, Solarbio) stains according to the manufacturer’s instructions. Images were acquired with the 3DHISTECH Slide Scanner.

### Immunofluorescence staining.

Heart cryosections were rinsed 3×5 minutes with PBS and blocked in 5% BSA, 5% donkey serum, 0.1% triton/PBS for 1 hour. For immunofluorescence staining of intercalated discs, fresh heart tissue was snap-frozen in liquid nitrogen and heart cryosections were fixed in 100% acetone at –20°C for 8 minutes before blocked. Sections were subsequently stained with primary antibodies against overnight and secondary antibodies. Nuclei were stained with DAPI. Primary and secondary antibodies are listed in Supplemental Table S1. Immunofluorescence images were acquired using confocal microscopy (Leica DMi8 or Nikon AX).

### RNA Sequencing of E16.5 FACS-Sorted Cardiomyocytes

Cardiomyocyte-specific Tax1bp3 conditional knockout embryos were generated by crossing Tax1bp3 floxed mice with Xmlc2-Cre mice on the Ai9 reporter background. Xmlc2-Cre; Ai9 mice served as controls, whereasTax1bp3 cKO; Ai9 embryos served as mutants. Embryos were collected at E16.5. Hearts were dissected and enzymatically dissociated into single-cell suspensions, and tdTomato-positive cardiomyocytes were isolated by fluorescence-activated cell sorting. Total RNA was extracted from sorted cardiomyocytes, and libraries were prepared using a low-input workflow and sequenced on an Illumina platform.

Differential expression analysis was performed using DESeq2 on gene-level raw count data. Lowly expressed genes were filtered, and count data were normalized to account for differences in sequencing depth across samples. Differentially expressed genes between Tax1bp3 cKO; Ai9 mutant and Xmlc2-Cre; Ai9 control cardiomyocytes were identified using DESeq2(1.50.2)[4], with P-values adjusted for multiple testing by the Benjamini-Hochberg method. Genes with an adjusted P-value $< 0.05$ and an absolute log2 fold change $> 0.58$ were considered significantly differentially expressed. Principal component analysis and sample clustering were performed using transformed count data to assess sample relationships and data quality.

### Single Cell RNA sequencing

**Single-Cell RNA Sequencing (scRNA-seq) Data Processing and Quality Control** Whole hearts from *Tax1bp3* cardiac-specific knockout (cKO) and control (CTRL) mice at embryonic days E13.5 (n = 3 per group) and E18.5 (n = 2 per group) were dissociated into single-cell suspensions and loaded onto the 10x Genomics Chromium platform for scRNA-seq library construction. Raw sequencing data were processed using the Cell Ranger pipeline (8.0.0, 10x Genomics) to align reads to the mouse reference genome (mm10) and generate gene-barcode expression matrices.

Subsequent data analyses were performed using the Seurat R package (5.5.0) in R software (4.5, 2)[5]. To ensure data quality, low-quality cells and potential doublets were filtered out based on the following criteria: cells with fewer than 200 or more than 10000 detected genes (nFeature_RNA), or with > 15% mitochondrial gene expression were excluded.

### Dimensionality Reduction, Integration, and Cell Type Annotation

For each dataset, gene expression was normalized using the NormalizeData function, and the top 2000 highly variable genes were identified using the FindVariableFeatures function. To correct for batch effects across biological replicates and different genotypes, datasets were integrated using the anchor-based integration method in Harmony[6].

Principal component analysis (PCA) was performed on the integrated dataset. The top 20 principal components were selected for clustering analysis using the FindNeighbors and FindClusters functions with an appropriate resolution 0.5. Uniform Manifold Approximation and Projection (UMAP) was employed for two-dimensional visualization of the cell clusters[7]. Cell lineages were annotated based on the expression of canonical marker genes, identifying distinct populations including cardiomyocytes (CMs), coronary vascular endothelial cells, endocardial endothelial cells, epicardium, fibroblasts, macrophages/monocytes, mast cells, pericytes, platelets, and vascular smooth muscle cells (VSMCs). Cell type proportions were calculated as the percentage of cells assigned to a specific cluster relative to the total number of cells in the respective condition.

### Sub-clustering Analysis of Cardiomyocytes

To further investigate the heterogeneity of cardiomyocytes at E13.5, cells annotated as CMs were extracted and subjected to a secondary round of dimensionality reduction and clustering. The subsetted data were re-scaled, and PCA and UMAP were re-computed. Sub-clusters representing specific anatomical or functional compartments of the developing heart (Atria, Atrioventricular Canal [AVC], Left Ventricular [LV] Compact, Outflow Tract [OFT], Right Ventricular [RV] Compact, Trabecular, and Cardiac Conduction System [CCS] CMs) were annotated based on the expression of established spatial and functional marker genes (e.g., *Myl2*,

*Nppa*, *Tbx3*, *Shox2*).

### Differential Gene Expression and Functional Enrichment Analysis

Differential gene expression between *Tax1bp3* cKO and CTRL groups within CM sub-clusters was performed using the Wilcoxon Rank Sum test via the FindMarkers function in Seurat. Genes with an adjusted $P$-value $< 0.05$ and an absolute log2 fold change $> 0.25$ were considered differentially expressed genes (DEGs).

To deduce the biological implications of the DEGs, Gene Ontology (GO) enrichment analysis of Biological Processes (BP) was conducted using the clusterProfiler R package (4.18.4)[8]. Additionally, specific macrophage subpopulations (e.g., *Spp1*+ macrophages) were analyzed similarly to identify enriched functional pathways. Enrichment results with a Benjamini-Hochberg adjusted $P$-value $< 0.05$ were considered statistically significant and visualized as bar plots or dot plots.

### Gene Module Scoring for Apoptosis

To evaluate the apoptotic potential within the right ventricular compartment, E13.5 Right Ventricular (RV) Compact cardiomyocytes were specifically subsetted from the Seurat object. An apoptosis-related gene signature was defined using a curated list of pro-apoptotic and mitochondrial apoptosis pathway genes: Bax, Bak1, Bok, Bcl2l11, Bbc3, Pmaip1, Bad, Bik, Bmf, Hrk, Bid, Bcl2l14, Bnip3, Bnip3l, Bcl2l13, Cycs, Apaf1, Diablo, Htra2, Aifm1, and Endog. The aggregate expression level of this gene set in individual cells was computed using the AddModuleScore function in Seurat, generating an 'Apoptosis Score' for each cell. Statistical differences in the Apoptosis Score between Tax1bp3 cKO and CTRL groups were evaluated using the Wilcoxon rank-sum test, with $P < 0.01$ considered statistically significant.

**Supplemental Table S1. Antibodies used in this study.**

| Antibody | Applications | Company | Catalog. No. |
| --- | --- | --- | --- |
| Endomucin (V.7C7) | IF | Santa Cruz | sc-65495 |
| Anti-Sarcomeric Alpha Actinin-RABBIT Monoclonal | IF | Abcam | ab68167 |
| Anti-alpha-actinin (mouse monoclonal) | IF | sigma | A7811 |
| Anti-N Cadherin antibody | WB | abcam | ab76057 |
| Anti-Connexin-43 antibody | WB | Sigma-Aldrich | C6219 |
| Monoclonal ANTI-FLAG® M2 antibody produced in mouse | WB | sigma | F1804 |
| Beta Actin Monoclonal antibody | WB | proteintech | 66009-1-IG |
| β-tubulin | WB | Beijing Ray Antibody Biotech | RM2003 |
| GAPDH Monoclonal antibody | WB | proteintech | 60004-1-IG |
| TAX1BP3 Polyclonal antibody | IF, WB | proteintech | 11692-1-AP |
| Alexa Fluor® 594 AffiniPure® Donkey Anti-Rat IgG (H+L) | IF | Jackson immunoresearch | 712-585-150 |
| Alexa Fluor® 488 AffiniPure® Donkey Anti-Mouse IgG (H+L) | IF | Jackson | 715-545-150 |

| | | | |
|---|---|---|---|
| | | immunoresearch | |
| Alexa Fluor® 488-conjugated AffiniPure Donkey Anti-Rabbit IgG (H+L) | IF | Jackson immunoresearch | 711-585-152 |
| Alexa Fluor® 595-conjugated AffiniPure Donkey Anti-Rabbit IgG (H+L) | IF | Jackson immunoresearch | 715-585-151 |
| Alexa Fluor® 594-conjugated AffiniPure Donkey Anti-Goat IgG (H+L) | IF | Jackson immunoresearch | 705-585-003 |
| Anti-Plakoglobin/γ-Catenin antibody produced in goat | WB, IF | sigma | SAB2500802 |
| β-catenin | WB | Santa Cruz | sc-7963 |
| ubiquitin Rabbit Polyclonal Antibody | WB | proteintech | 10201-2-AP |
| Anti-Ubiquitin (linkage-specific K63) | WB | Abcam | ab179434 |
| Anti-Ubiquitin (linkage-specificK48) | WB | Abcam | ab140601 |
| alpha 1 Sodium Potassium ATPase/ATP1A1 antibody (C464.6) | WB | Santa Cruz | sc-21712 |
| iASPP Polyclonal antibody | WB, IP | proteintech | 18590-1-AP- |
| BRCC36 (D5E5H) Rabbit mAb | WB, IP | cell signal technology | 18215S |
| GFP Tag Mouse Monoclonal Antibody | WB | Beyotime Biotechnology | AF2882 |

| | | | |
|---|---|---|---|
| HA Tag Mouse Monoclonal Antibody | WB | Beyotime Biotechnology | AF2858 |
| Peroxidase-conjugated AffiniPure™ Goat Anti-Rabbit IgG (H+L) | WB | Jackson immunoresearch | 111-035-003 |
| Peroxidase-conjugated AffiniPure Goat Anti-Mouse IgG (H+L) | WB | Jackson immunoresearch | 115-035-003 |
| HRP-conjugated Affinipure Rabbit Anti-Goat IgG(H+L) | WB | Proteintech | SA00001-4 |

Abbreviation: WB, western blotting; IP, Immunoprecipitation; IF, immunofluorescence

**Supplemental Table S2. Reagents used in this study.**

| Reagent | Applications | Company | Catalog. No. |
| --- | --- | --- | --- |
| Biotin | Biotinylation | sigma | B4501-1g |
| DreamTaq Green PCR Master Mix (2X) | Genotyping | Thermo Fisher | K1082 |
| 100bp ladder DNA marker | Genotyping | Biomed | MD112 |
| PrimeScript™ II 1st Strand cDNA Synthesis Kit | Clone | Takara | 6210A |
| 2×Phanta Flash Master Mix | Clone | Vazyme | P510 |
| FastPure Gel DNA Extraction Mini Kit | Clone | Vazyme | DC301-01 |
| Gibson Assembly®Master Mix | Clone | NEB | E2611L |
| Hi-T4™DNA Ligase | Clone | NEB | M2622S |
| DH5α Competent cells | Clone | Biomed | BC102 |
| LB Broth Powder | Clone | Sangon Biotech | A507002-0250 |
| EndoFree Midi Plasmid Kit | Clone | TIANGEN | DP108 |
| In-Fusion®HD Cloning Plus | Clone | Takara | 638909 |

| | | | |
|---|---|---|---|
| HindII | Clone | NEB | R0104S |
| BamHI | Clone | NEB | R0136S |
| Hematoxylin | Histology analysis | ZHDLSW | DL-ZH1701 |
| Eosin | Histology analysis | ZHDLSW | DL-ZH1901 |
| Masson’s Trichrome Kit | Histology analysis | Solarbio | G1340 |
| Von kossa | Histology analysis | Solarbio | G3282 |
| Oil Red O Staining Solution | Histology analysis | Servicebio | G1015 |
| Click-iT™ EdU Cell Proliferation Kit for Imaging, Alexa Fluor™ 594 dye | Cell Proliferation | Invitrogen | C10339 |
| EdU (5-ethynyl-2’-deoxyuridine) | Cell Proliferation | Invitrogen | A10044 |
| VECTASHIELD Antifade Mounting Medium with DAPI | IF | Vector | H-1200-10 |
| In Situ Cell Death Detection Kit, Fluorescein | Cell Apoptosis | Roche | 11684795910 |
| Donkey serum | IF | Absin | abs935 |
| Dulbecco's Modified Eagle Medium | Cell culture | Gibco | C11995500BT |
| Medium 199 | Cell culture | Keygen Biotech | KGL1401-500 |
| Fetal bovine serum | Cell culture | Gibco | 10099141 |

| | | | |
|---|---|---|---|
| Horse serum horse serum | Cell culture | BI | C2510-0500 |
| Penicillin-Streptomycin | Cell culture | VivaCell | C3420-0100 |
| Glutamine | Cell culture | Gibco | 5050061 |
| HEPES | Cell culture | Corning | 25-060-Cl |
| DMEM/F12 | Cell culture | Thermos | C11330500BT |
| BrdU (5-Bromo-2'-deoxyuridine) | Inhibition | MCE | HY-15910 |
| Cycloheximide | Inhibition | MCE | HY-12320 |
| Gibco™ BASIC HBSS, no Calcium, no Magnesium, no Phenol Red | Cell isolation | Gibco | C14175500BT |
| 0.25%Trypsin & 0.02%EDTA (no Calcium, no Magnesium) | Cell isolation | Jinxin Technology | GX15400 |
| 0.25%Trypsin-EDTA | Cell culture | Gibco | 25200072 |
| Collagenase, Type 2 | Cell isolation | Worthington | LS004176 |
| Anti-GFP Nanbody Magarose Beads | Co-immunoprecipitation | AlpaLifeBio | KTSM1334 |
| Anti FLAG Nanobody Magarose Beads | Co-immunoprecipitation | AlpaLifeBio | KTSM1361 |
| Anti-HA Nanobody IP kit (Magarose) | Co-immunoprecipitation | AlpaLifeBio | KTSM1363 |
| Streptavidin Magarose Beads | Streptavidin pulldown | AlpaLifeBio | KTSM1348 |
| rProtein A Magarose beads | Co-immunoprecipitation | AlpaLifeBio | KTSM1801 |

| | | | |
|---|---|---|---|
| Membrane and Cytosol Protein Extraction Kit | Protein isolation | Beyotime | P0033 |
| Lipofectamine 3000 Transfection Reagent | Transfection | Invitrogen | L3000015 |
| Opti-MEM™ I Reduced Serum Medium | Transfection | Gibco | 31985070 |

**Supplemental Table S3. Primers used for plasmids DNA constructs.**

| Plasmids DNA | Primers (5’-3’) |
| --- | --- |
| 3xFLAG-IASPP-F | GTTCCAGATTACGCTAAGCTTATGGACAGCGAAGCATTCCA |
| 3xFLAG-IASPP-R | CAGGGATGCCACCCGGGATCCCTAGATTTTGCTCCGCTGAGAC |
| IASPP-1-819-F | AGTGAAGTCTTAGAGCTGTACAAGTCTAGAGGATCCCG |
| IASPP-1-819-R | TACAGCTCTAAGACTTCACTCTAGGGAAGAGCCC |
| IASPP-1-723-F | TGACGGCGCCTAGAGCTGTACAAGTCTAGAGGATCCCG |
| IASPP-1-723-R | TACAGCTCTAGGCGCCGTCACTGAGAGTG |
| IASPP-1-602-F | GAGCATGGAGTAGAGCTGTACAAGTCTAGAGGATCCCG |
| ASPP-1-602-R | TACAGCTCTACTCCATGCTCTGAGGCTGCT |
| IASPP-1-294-F | CCTGGATGGGTAGAGCTGTACAAGTCTAGAGGATCCCG |
| IASPP-1-294-R | TACAGCTCTACCCATCCAGGCTGCTCTCTC |
| IASPP-295-825-F | AAAGCTTATGCTGGGGGCCAGTGGC |

| | |
|---|---|
| IASPP-295-825-R | TGGCCCCCAGCATAAGCTTTAGCTTGTCATCGTCATCCT |
| 3xHA-BRCC3-F | CGCTAAGCTTATGGCGGTGCAGGTGG |
| 3xHA-BRCC3-R | TATCGAATTCTTATTCTAGGGAAGACAGCTCTTCCATAAGC |
| I33T-F | CTTGGGCTTCAGTACTGGAGGTGGG |
| I33T-R | ATTAAGTTCTCACCTTGACGCAACTTAT |

**Supplemental Table S4. Primers used for mice genotyping.**

| Gene | Primers (5’-3’) | Product bp |
| --- | --- | --- |
| Tax1bp3 floxed | AGGATTGGAGAGATGCTGTGG<br>ACACTCATCTTCGTGAGGAAGG | WT: 150bp<br>Mutant: 284bp |
| Xmlc2-Cre | GTTCGCAAGAACCTGATGGACA<br>CTAGAGCCTGTTTTGCACGTTC | Mutant: 290bp |
| Tax1bp3 I33T | ACGGCAAAAGAACAGGTCCT<br>ATGCCAAGAGTTCAGAGCCC | WT: 430bp<br>Mutant: 535bp |

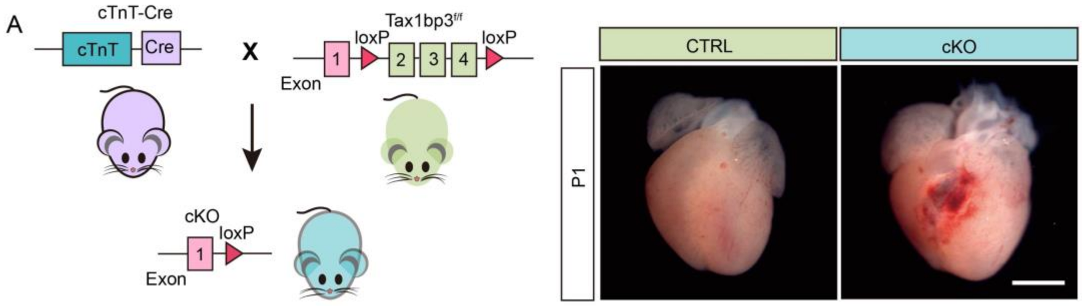


**Supplemental Figure S1. Tax1bp3 cKO mediated by cTnT-Cre results in structural abnormalities of the right ventricle at neonatal stage.** (A) Strategy for generating Tax1bp3 cKO mice by crossing Tax1bp3$^{f/f}$ (Tax1bp3 floxed) mice with cTnT-Cre mice(left) and representative whole-heart morphological images from postnatal day 1 (P1) mice. Scale bar = 1 mm.

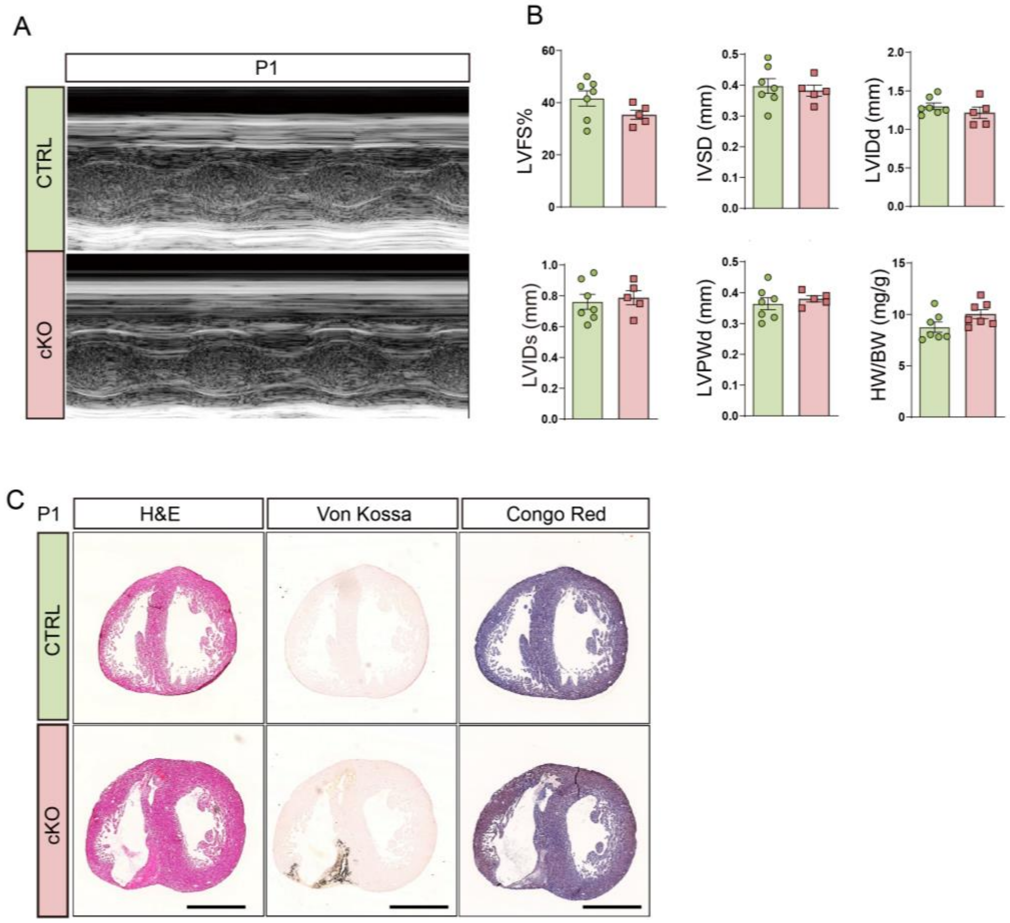


**Supplemental Figure S2. No significant differences in cardiac function between CTRL**

**and cKO mice at neonatal stage.** (A) Representative M-mode images of the left ventricle (LV) from control (CTRL) and Tax1bp3 cardiomyocyte-specific knockout (cKO) mice at P1. (B) Quantitative analysis of cardiac function and geometry, including LV fractional shortening (LVFS), LV end-systolic/end-diastolic internal diameters (LVIDs, LVIDd), LV end-diastolic posterior wall thickness (LVPWd), Interventricular septal end-diastolic thickness (IVSD) and ratios of heart weight to body weight (HW/BW). n = 5-7 mice per group. Data are presented as mean ± SEM. (C) Representative images of P1 heart sections subjected to Hematoxylin and Eosin (H&E) (left), Von Kossa (middle), Congo Red (right) staining. Scale bar = 1mm.

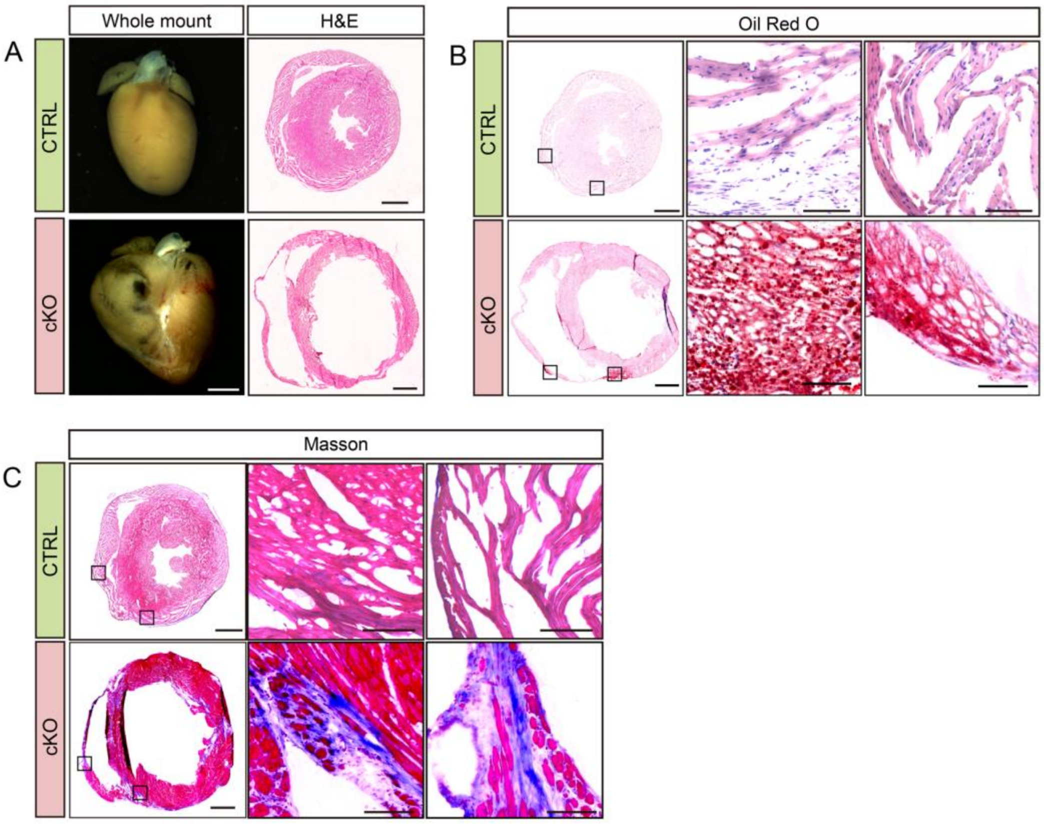


**Supplemental Figure S3. Morphological and histological phenotype of cardiomyocyte-specific deletion *Tax1bp3* mice.** (A) Representative whole-mount heart images (left) and hematoxylin and eosin-stained (right) showing ventricular dilation and wall thinning in 12-week-old mice CTRL and cKO mice. (B and C) Representative histological sections stained with Oil Red O to assess lipid accumulation (B) and with Masson’s trichrome to assess interstitial fibrosis (C). Scale bars: 1mm. Images show two-chamber view cross-sections together with higher-magnification views. Scale bars: 100 μm

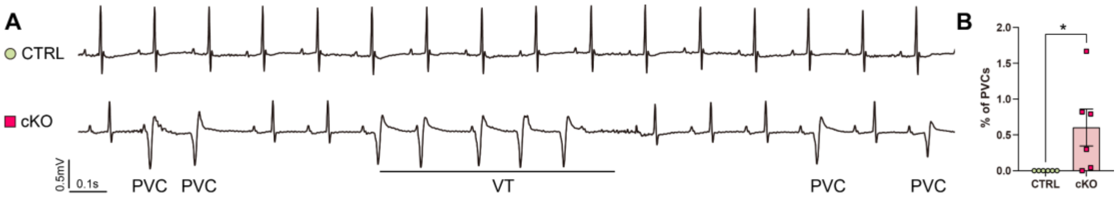


**Supplemental Figure S4. The ECG of cardiomyocyte-specific deletion *Tax1bp3* mice.** (A) ECG recoded representative curves from 16-week-old mice CTRL and cKO mice. Scale bars, vertical, 0.5 mV; horizontal, 0.1s. (B) Percent PVCs (% PVCs), respectively, obtained from the entire 5-minute ECG recording for each animal. Data presented as mean ± SEM; Statistical significance was determined by unpaired 2-tailed Student’s t test. *$P<0.05$ versus the CTRL group.

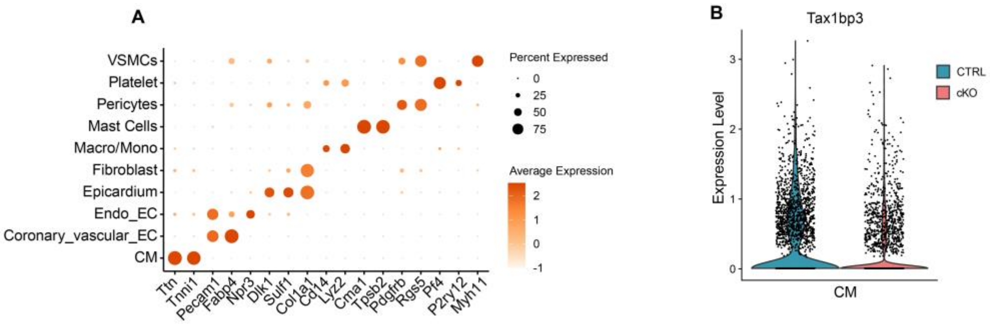


**Supplemental Figure S5. Single-cell RNA sequencing (scRNA-seq) analysis of cardiac cellular composition in Tax1bp3 cardiac-specific knockout and control mice at E18.5.** (A) Dot plot showing the expression of canonical marker genes used to annotate distinct cell populations in E18.5 hearts. Dot size represents the percentage of cells expressing the indicated gene (Percent Expressed), and color intensity reflects the scaled average expression level (Average Expression). Ten major cell populations were identified: cardiomyocytes (CM; *Ttn*, *Tnni1*), coronary vascular endothelial cells (Coronary_vascular_EC; *Pecam1*, *Fabp4*), endocardial endothelial cells (Endo_EC; *Npr3*), epicardial cells (Epicardium; *Dlk1*, *Sulf1*), fibroblasts (*Col1a1*), monocytes/macrophages (Macro/Mono; *Cd14*, *Lyz2*), mast cells (*Cma1*, *Tpsb2*), pericytes (*Pdgfrb*), platelets (*Rgs5*, *Pf4*, *P2ry12*), and vascular smooth muscle cells (VSMCs; *Myh11*). (B) Violin plot comparing *Tax1bp3* expression levels in cardiomyocytes (CM) between control (CTRL, blue) and *Tax1bp3* conditional knockout (cKO, pink) hearts at E18.5. Each dot represents an individual cell.

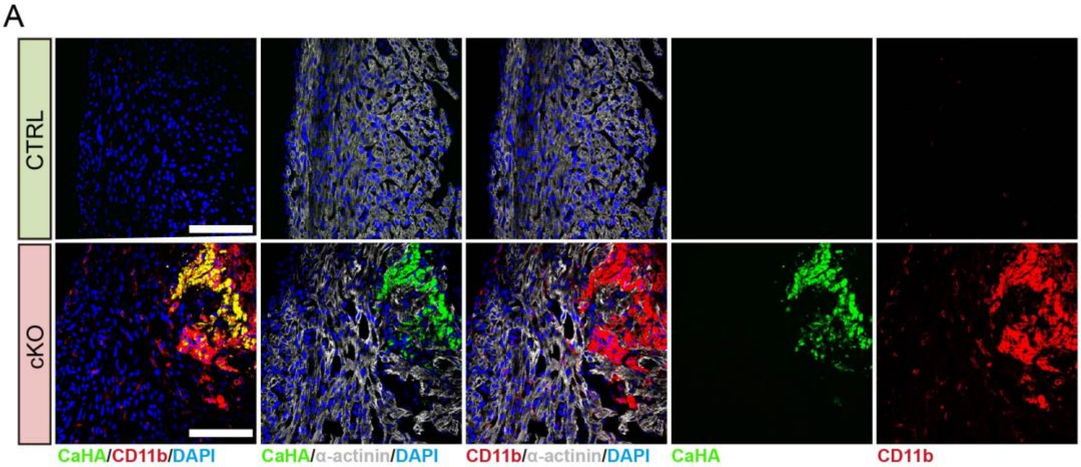


**Supplemental Figure S6. CaHA deposition accompanied by $CD11b^{+}$ myeloid cell infiltration is observed in cKO myocardium.** (A) Representative immunofluorescence images of Calcium hydroxyapatite (CaHA; green), CD11b (red) and α-actinin (gray) in control and Tax1bp3 cKO myocardium. Nuclei were stained with DAPI (blue). Scale bars=100μm.

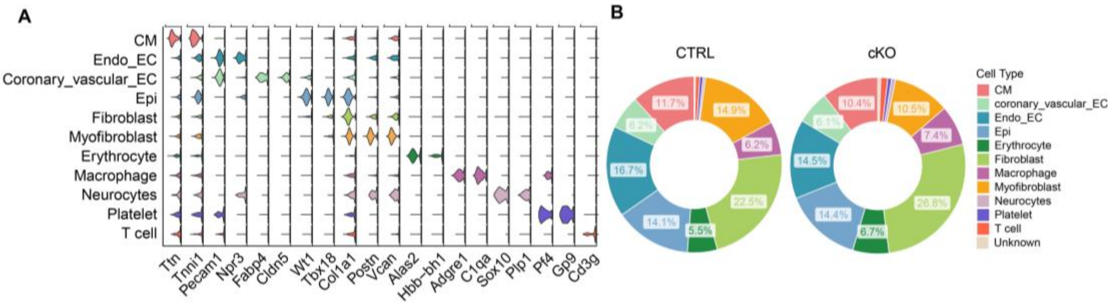


**Supplemental Figure S7. Single-cell RNA sequencing (scRNA-seq) analysis of cardiac cellular composition in Tax1bp3 cardiac-specific knockout and control mice at E13.5.** (A) Stacked violin plots displaying the expression distributions of representative marker genes across the eleven cell populations identified in E13.5 hearts: cardiomyocytes (CM; *Ttn*, *Tnni1*), endocardial endothelial cells (Endo_EC; *Pecam1*, *Npr3*), coronary vascular endothelial cells (Coronary_vascular_EC; *Fabp4*, *Cldn5*), epicardial cells (Epi; *Wt1*, *Tbx18*), fibroblasts (*Col1a1*), myofibroblasts (*Postn*, *Vcan*), erythrocytes (*Alas2*, *Hbb-bh1*), macrophages (*Adgre1*, *C1qa*), neurocytes (*Sox10*, *Plp1*), platelets (*Pf4*, *Gp9*), and T cells (*Cd3g*). (B) Doughnut charts illustrating the relative proportions of each cell population in CTRL and cKO hearts at E13.5.

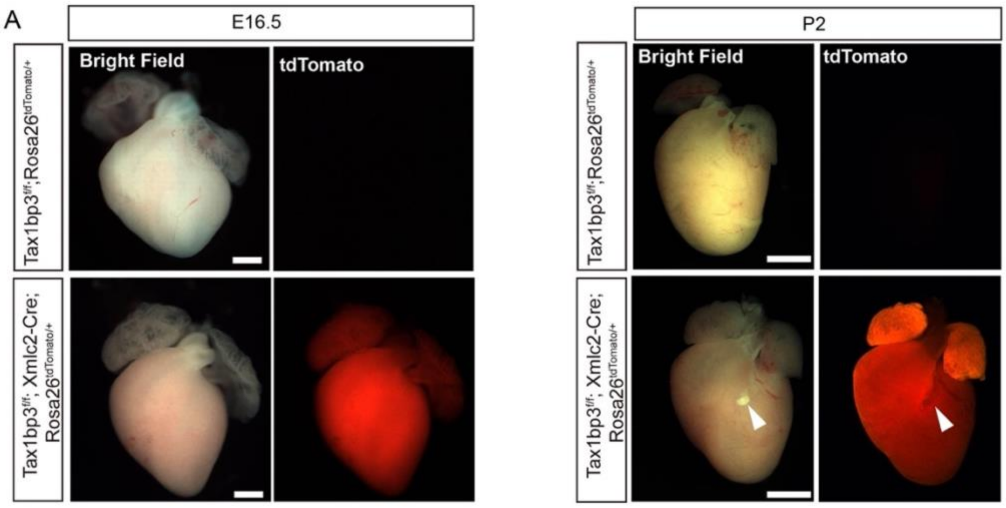


**Supplemental Figure S8. Lineage tracing of cardiomyocytes in Tax1bp3 cKO mice using the Ai9 tdTomato reporter line.** (A) Representative brightfield images and fluorescence image (tdTomato, red) of the whole-mount heart from $Tax1bp3^{f/f}$; $Rosa26^{tdTomato/+}$ and $Tax1bp3^{f/f}$; Xmlc2-Cre; $Rosa26^{tdTomato/+}$ mice at E16.5 and P2. Scale bar = 1mm.

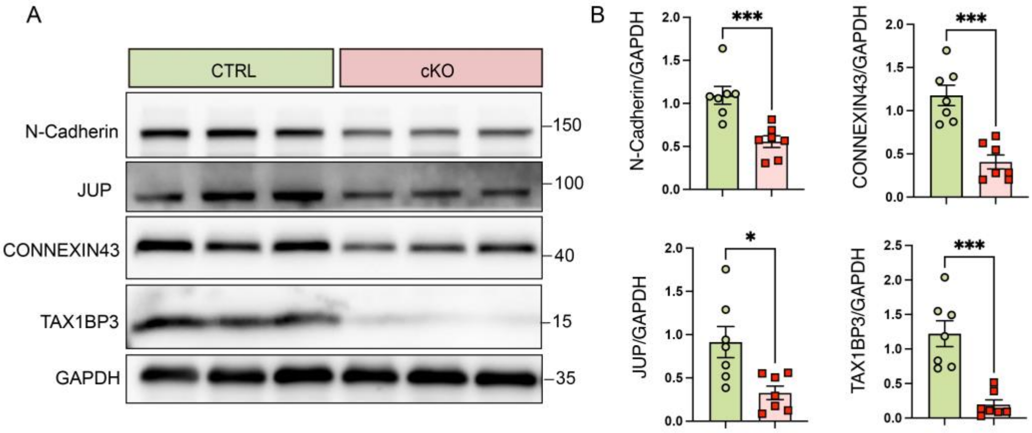


**Supplemental Figure S9. Decreased intercalated disc junctional components in Tax1bp3 cKO mice.** Representative western blots (A) and quantitative analysis (B) of TAX1BP3, N-Cadherin, JUP and CONNEXIN43protein levels in heart tissues from CTRL and Tax1bp3 cKO mice. Data are presented as mean ± SEM. Statistical significance was determined using the unpaired two-tailed Student’s t-test. * $P < 0.05$.

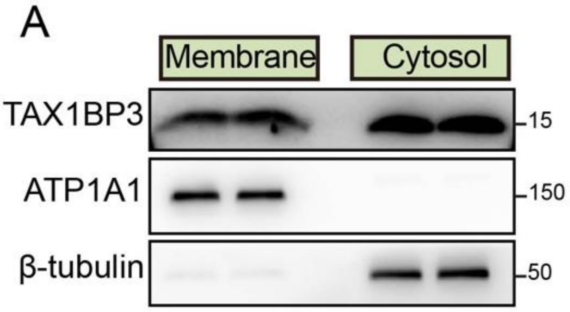


**Supplemental Figure S10. Subcellular fractionation showing TAX1BP3 expression in the both membrane and cytosol.** (A) Subcellular fractionation assays showing representative western blots of TAX1BP3 in the membrane and cytosol fractions from control mice. ATP1A1 and β-Tubulin serve as markers for the membrane and cytosol fractions, respectively.

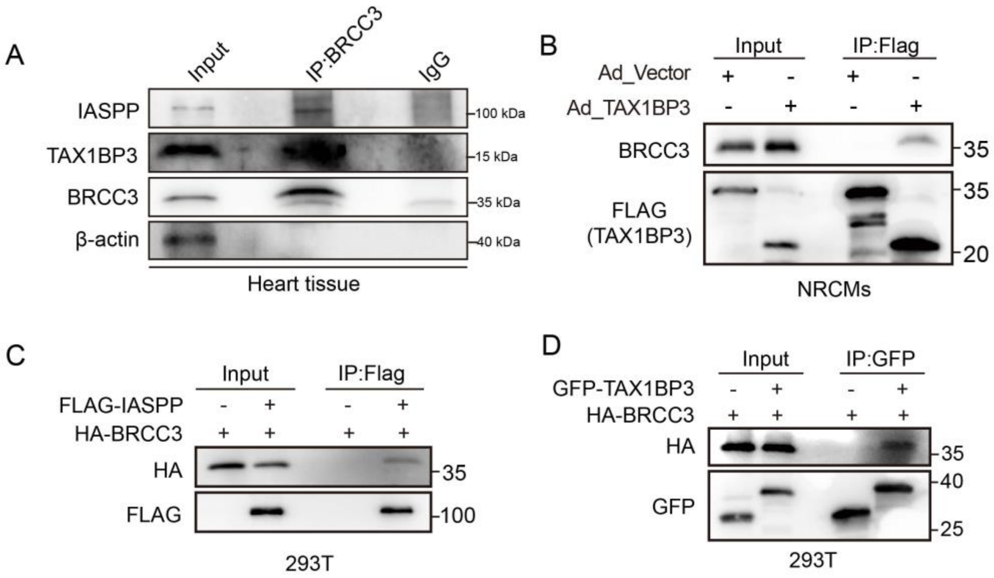


**Supplemental Figure S11. The physical association among TAX1BP3, IASPP, and BRCC3.** (A) Co-IP assay showing the endogenous interaction between BRCC3 and iASPP and between BRCC3 and TAX1BP3 in mouse heart tissues. (B) Co-IP assay in NRCMs confirming the interaction between FLAG-TAX1BP3 and endogenous BRCC3. (C-D) Co-IP assays validating the pairwise interactions between FLAG-IASPP and HA-BRCC3 (C), and between GFP-TAX1BP3 and HA-BRCC3 (D) in HEK293T cells.

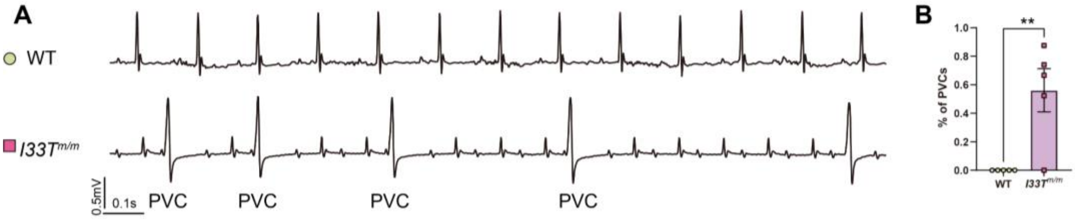


**Supplemental Figure S12. The ECG of I33T mutant mice.** (A) ECG recoded representative curves from 16-week-old mice WT and I33T mutant mice. Scale bars, vertical, 0.5 mV; horizontal, 0.1s. (B) Percent PVCs (% PVCs), respectively, obtained from the entire 5-minute ECG recording for each animal. Data presented as mean ± SEM; Statistical significance was determined by unpaired 2-tailed Student’s t test. **$P<0.01$ versus the WT group.

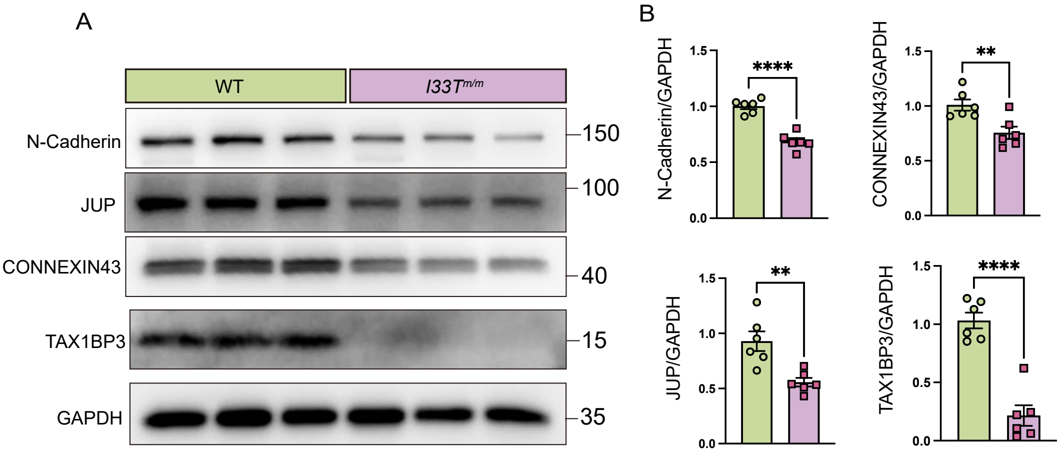


**Supplemental Figure S13. Decreased intercalated disc junctional components in $I33T^{m/m}$ mice.** Representative western blots (A) and quantitative analysis (B) of TAX1BP3, N-Cadherin, JUP and CONNEXIN43 protein levels in heart tissues from WT and $I33T^{m/m}$ mice. Data are presented as mean ± SEM. Statistical significance was determined using the unpaired two-tailed Student’s t-test. ** $P < 0.01$, **** $P < 0.0001$.

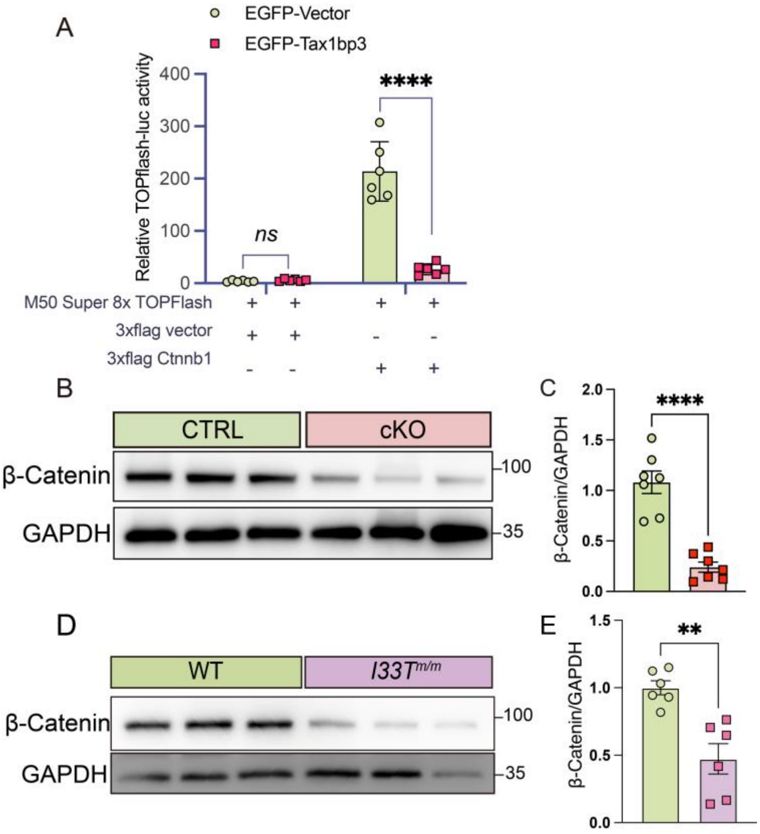


**Supplemental Figure S14. TAX1BP3 deficiency markedly decreases myocardial β-catenin protein expression.** (A) Dual-luciferase reporter assay measuring relative TOPflash luciferase activity in HEK293T cells transfected with M50 Super 8x TOPFlash reporter, along with 3xflag vector or 3xflag Ctnnb1, in the presence of EGFP-Vector or EGFP-Tax1bp3. (B and C) Representative western blots and quantitative analysis of β-Catenin protein levels in heart tissues from CTRL and Tax1bp3 cKO mice. (D and E) Representative western blots and quantitative analysis of β-Catenin protein levels in heart tissues from WT and I33Tm/m mice. Data are presented as mean ± SEM. Statistical significance was determined using the unpaired two-tailed Student’s t-test. ** $P < 0.01$, ****$P < 0.0001$.
